# A Specific and Quantitative Fluorogenic Tag-Probe System for Live-Cell Imaging of R-loop Dynamics

**DOI:** 10.64898/2026.12.22.776024

**Authors:** Shuangzi Luo, Jiazheng Lin, Yifan Li, Siyu Liu, Xinyi Wang, Di Wu, Xiaoyu Zhang, Chunhui Jiang, Huo Su, Taihong Wu, Fei Zhao, Shi Kuang, Zhou Nie, Wei Li, Bi Shi

## Abstract

R-loops are crucial nucleic acid structures whose dysregulation is linked to genome instability and disease. Their specific, dynamic, and quantitative visualization in living cells has remained a major methodological challenge. Here, we developed a bimodal fluorogenic sensor that integrates a high-fidelity targeting module, PYP3R-tagged catalytically inactive RNase H1, with a conditionally activated synthetic probe, YOCNB. The system enforces a two-step verification for signal generation: the probe must first bind the PYP3R-tag localized at R-loop sites and then intercalate into the RNA-DNA hybrid, ensuring specificity while substantially reducing background fluorescence. This design reduces the dependence of fluorescence intensity on sensor expression over the tested range, supporting more reliable quantitative comparisons. The system’s rigorous validation confirmed its accurate reporting of R-loop dynamics under both genetic perturbations and pharmacological treatments. Moreover, it revealed the specific enrichment of R-loops in transcriptionally active compartments such as the nucleolus, alongside their clear exclusion from heterochromatic regions. This work provides a live-cell tool that overcomes the limitations of existing methods, paving the way for real-time investigation of R-loop homeostasis in genome function and disease.

**Graphical abstract:** 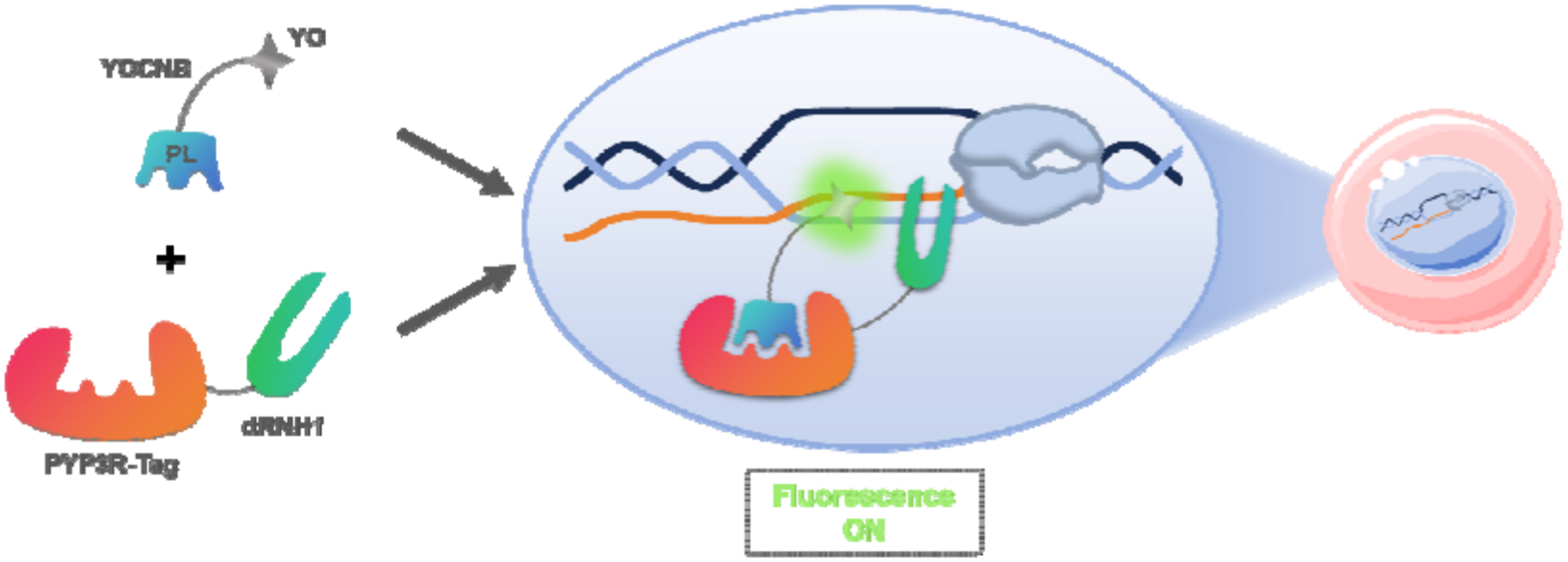

**Significance Statement:** R-loops are three-stranded structures mainly formed during transcription that impact gene expression and genome stability. Despite their importance in cancer and disease, studying them in living cells has been technically challenging. Here, we developed an imaging system that overcomes this limitation using a two-step verification process: a targeting component finds R-loop sites, then a fluorescent probe lights up only upon inserting into the structure. This design substantially reduces background fluorescence while enabling precise quantification. Using this tool, we discovered that R-loop signals are enriched in active nuclear compartments like the nucleolus but avoid silenced regions, revealing principles of their spatial organization. Our method enables real-time visualization of R-loop dynamics, opening new avenues for understanding their roles in health and disease.

## Introduction

R-loops are three-stranded nucleic acid structures, composed of a complementary RNA-DNA hybrid and a displaced single-stranded DNA (ssDNA). Recent studies have shown that R-loops play essential roles in maintaining chromosomal homeostasis and normal cellular physiology (1). During transcription, RNA polymerase (RNAP) transiently maintains a short (∼8-10 bp) RNA-DNA hybrid within the transcription bubble, whereas canonical R-loops arise when nascent RNA reanneals to the template DNA outside the polymerase, displacing the non-template strand (2,3). However, under cellular stress or dysfunction, such as RNAP II pausing or collisions between R-loops and replication forks, R-loops are prone to aberrant accumulation. This dysregulation leads to DNA damage and genomic instability, which are associated with cancer susceptibility and neurodegeneration (4-6). Therefore, a method capable of quantifying and visualizing R-loops in living cells is essential, as real-time observation of their dynamics is fundamental to understanding their roles in both normal genomic function and disease mechanisms.

The S9.6 antibody, which specifically recognizes RNA-DNA hybrids, has been a cornerstone tool for localizing R-loops via immunofluorescence (7). It has also enabled foundational genome-wide mapping techniques such as DRIP-seq (8). However, its specificity has been questioned, as it exhibits cross-reactivity with double-strand RNA (dsRNA) (9). Therefore, an alternative method employing a catalytically inactive RNase H1 mutant (dRNH1, D210N) fused to GFP was developed for R-loop detection, offering improved specificity (10). This superior specificity has enabled the accurate and precise mapping of R-loop distribution, but the method required cell fixation and therefore could not report R-loop dynamics in living cells. Subsequently, a live-cell imaging method based on a tandem array of three hybrid binding domain (3HBD) derived from RNase H1 and fused to GFP was reported (11). Nonetheless, factors such as high background fluorescence and variable transfection efficiency may affect this method, reducing the reliability of quantitative analysis due to the consequent signal overlap between bound and unbound probes.

To overcome these limitations, we present a fluorogenic live-cell imaging system for the dynamic and quantitative detection of R-loops. The sensor comprises two functional modules. The targeting module contains catalytically inactive RNase H1 (dRNH1), which serves as a high-affinity recognition scaffold for RNA-DNA hybrids (10,12). The signal generating module is based on the PYP3R/YOCNB receptor-ligand system, an established live-cell imaging strategy in which high-affinity molecular recognition directs an exogenous fluorophore to a specific protein tag (13,14). YOCNB contains an oxazole-yellow-derived fluorogenic moiety whose fluorescence is strongly enhanced upon intercalation into double-strand nucleic acid structures (15,16). Thus, dRNH1-mediated hybrid recognition recruits the PYP3R-bound fluorogenic probe to R-loop-associated nucleic acids, where local fluorescence enhancement generates the imaging signal. This dual-recognition mechanism ensures that signal generation is strictly contingent on the presence of an R-loop at the PYP3R-dRNH1-bound site, thereby virtually eliminating off-target background (17).

By integrating dRNH1-mediated targeting with conditional fluorescence activation, we constructed the PYP3R-dRNH1/YOCNB imaging system (Fig. 1A). In contrast to conventional fluorescent-protein-based probes that emit continuously regardless of target binding, this fluorogenic design couples signal generation to the local molecular environment at sensor-bound sites, thereby improving signal contrast and facilitating quantitative analysis. To our knowledge, this represents the first application of a fluorogenic receptor-ligand system to live-cell R-loop imaging. After validating the sensor through genetic and pharmacological perturbations of R-loop metabolism, we applied it to investigate R-loop dynamics and spatial organization at transcriptionally active and inactive nuclear regions.

**Fig. 1.**
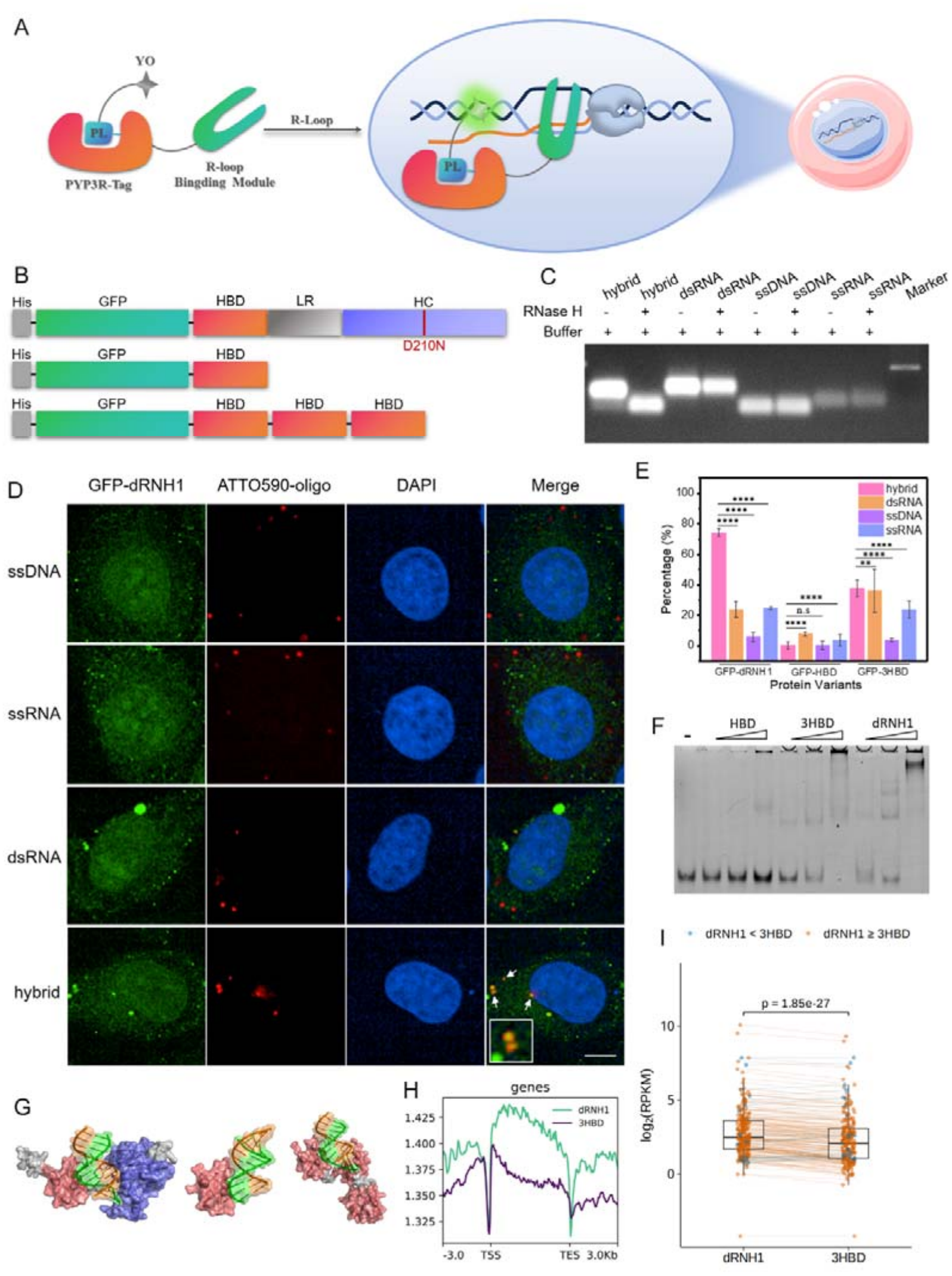
Design and validation of a bimodal fluorogenic R-loop sensor based on dRNH1. (A) The sensor consists of two components: a PYP3R dRNH1 fusion protein and the YOCNB probe. dRNH1 targets R loops, recruiting PYP3R to these sites. YOCNB binds PYP3R and becomes fluorescent only upon intercalation into RNA DNA hybrids, enabling specific, real time R loop detection. (B) Schematic illustration of GFP-dRNH1, GFP-HBD and GFP-3HBD fusion protein constructs. HBD, hybrid binding domain; HC, hybrid catalytic domain; His, His-tag; LR, linker region. (C) Verification of substrate specificity by RNase H1 digestion: RNA-DNA hybrids, dsRNA, ssDNA and ssRNA. (D) Imaging of HeLa cells transfected with ATTO 590-labeled RNA-DNA hybrids, dsRNA, ssDNA, or ssRNA, and probed with GFP-dRNH1. Scale bar, 10 μm. (E) Comparison of GFP foci co-localization with ATTO 590-labeled oligonucleotides stained with GFP-dRNH1, GFP-HBD, or GFP-3HBD variants. (F) EMSA. ATTO 590-labeled hybrids were incubated with increasing concentrations of GFP-HBD, GFP-3HBD and GFP-dRNH1. The resulting complexes were resolved by a native polyacrylamide gel electrophoresis. (G) Molecular docking models showing the binding of the RNA-DNA hybrids to dRNH1, HBD and 3HBD, generated using HDOCK software. (H) Metagene analysis of R-ChIP signals comparing the binding efficiency of dRNH1 and 3HBD to genomic R-loops across gene regions. Average signal intensities were aligned to transcription start sites (TSS) and transcription end sites (TES). (I) R-ChIP analysis comparing the binding efficiencies of dRNH1 and 3HBD to genomic R-loops. Binding efficiencies (log RPKM) were compared between genes showing dRNH1 < 3HBD and those showing dRNH1 ≥ 3HBD.

## Materials and methods

### Molecular Cloning and Plasmid Construction

All oligonucleotides used for plasmid construction in the present study are listed in Supplementary Table 1. The sgRNA sequences are provided in Supplementary Table 2. Cloning was performed using standard molecular biology techniques.

The template for the RNase H1 constructs was a plasmid encoding N-terminal His-GFP-tagged, catalytically inactive RNase H1 (dRNH1; Addgene #174448). From this, the sequence encoding the hybrid binding domain (HBD) was amplified by PCR. A synthetic gene fragment encoding three tandem HBD repeats (3HBD) was purchased from Sangon Biotech. Both the HBD and 3HBD fragments were subcloned into the pET-28a vector for bacterial expression using T4 DNA ligase (Vazyme, C301-01). For mammalian expression, the dRNH1 and 3HBD sequences, each fused to a nuclear localization signal (NLS) and EGFP, were cloned as NheI/XhoI fragments into the pcDNA5/FRT/TO vector (Thermo Fisher) to generate N-terminal Flag-HA-tagged fusion proteins. The PYP3R receptor tag was subcloned from a bacterial expression vector into the same pcDNA5 backbone. The core sensor constructs were assembled using one-step homologous recombination (Vazyme, C117-01). This generated pcDNA5-PYP3R-linker-dRNH1 and pcDNA5-PYP3R-linker-dRNH1-BFP, with the BFP variant containing a C-terminal blue fluorescent protein tag. A pcDNA5-Flag-mCherry-LacI construct for locus visualization was similarly generated by recombining mCherry and LacI sequences into the pcDNA5 vector. For genetic perturbations, an RNase H1-targeting shRNA plasmid was designed using the Sigma Aldrich online tool. The oligonucleotides encoding the shRNA, along with a puromycin resistance gene for selection, were cloned into a pLKO.1 vector backbone. For overexpression, the wild-type RNase H1 coding sequence was cloned as an NheI/NotI fragment into the pCDH lentiviral vector. To generate hybrid-binding-deficient controls, the W43A, K59A and K60A substitutions were introduced into RNase H1 together with the catalytic D210N mutation, and the resulting RNase H1 WKKD sequence was assembled into pcDNA5-PYP3R-dRNH1 WKKD with or without a C-terminal BFP tag. For endogenous-locus imaging, Pepper-modified sgRNA cassettes targeting two independent sequences within each of APOE and FUS were assembled in lentiCRISPRv2-derived vectors containing NLS-FLAG-dCas9. The miniCMV-tdTomato-tDeg (A gift from Xing Li, Addgene plasmid # 217521) construct was used as the fluorogenic fCRISPR reporter. All final plasmid constructs were verified by diagnostic restriction enzyme digestion and sequencing.

### Cell Culture and Transfection

HeLa, HEK293T, and U2OS cell lines were obtained from the American Type Culture Collection (ATCC). All cell lines were routinely tested for mycoplasma contamination and authenticated by short tandem repeat (STR) profiling. Cells were cultured in DMEM supplemented with 10% FBS (Biochannel, China) and 1% penicillin streptomycin glutamine at 37 °C in a humidified incubator with 5% CO. U2OS LacO TRE cells containing a LacO array were a gift from Dr. T. Stukenberg (University of Virginia, USA) and were maintained in DMEM GlutaMAX medium (Thermo Fisher Scientific) supplemented with 10% FBS.

For siRNA transfection (10), cells were transfected with 20 nM siRNA using Lipofectamine 3000 reagent (Thermo Fisher Scientific) according to the manufacturer’s protocol, omitting the P3000 enhancer to minimize nuclear entry of the transfection complex.

siSETX: GCCAGAUCGUAUACAAUUA

siBRCA1: AGAAUCCUAGAGAUACUGAA

siPTBP1: GCCUCAACGUCAAGUACAA

siZNF326: GCAUGAGUGUAUGGUGAAUAA

sihnRNPK: GCCUCCAUCUAGAAGAGAUUA

### Preparation of Nucleic Acid Substrates

ATTO 590-labeled oligonucleotides were resuspended in nuclease-free DEPC water to 20 µM. To generate fluorescent substrates, ATTO 590-ssDNA was annealed with complementary ssRNA or ssDNA to form fluorescent RNA-DNA hybrids or double-stranded DNA (dsDNA), respectively. ATTO 590-ssRNA was annealed with the complementary ssRNA to form fluorescent double-stranded RNA (dsRNA). Single-stranded ATTO 590-labeled oligonucleotides served as controls. Annealing was performed by mixing 5 µL of each complementary strand with 1.1 µL of 10× annealing buffer (0.1 M Tris-HCl, pH 8.0, 0.5 M NaCl), heating the mixtures to 95°C for 5 min, and allowing them to cool slowly to room temperature in the dark. Samples were aliquoted and stored at –80°C. Unlabeled ssDNA and ssRNA were prepared identically at 20 µM and annealed with their respective complementary strands using the same protocol to generate unlabeled RNA-DNA hybrids, dsDNA, and dsRNA. To validate substrate formation and structural integrity, the annealed products were confirmed by RNase H (Vazyme, JE2301KA) digestion. Reactions containing annealed substrates were incubated with RNase H at 37°C for 1 hour. Products were analyzed by agarose gel electrophoresis. RNase H selectively degraded only the RNA-DNA hybrid substrates, confirming the successful formation of the intended structures (18).

ATTO590-ssDNA: GTACCGGGATCCTCTAGAGTCGAGCGTCGATCCGAACTTGGCACTGGCCGTCGTTACAAC

ATTO590-ssRNA: GUACCGGGAUCCUCUAGAGUCGAGCGUCGAUCCGAACUUGGCACUGGCCGUCGUUACAAC

Unlabeled ssDNA: Identical sequence to ATTO 590-ssDNA

Unlabeled ssRNA: Identical sequence to ATTO 590-ssRNA

complementary ssDNA: GTTGTAACGACGGCCAGTGCCAAGTTCGGATCGACGCTCGACTCTAGAGGATCCCGGTAC

complementary ssRNA: GUUGUAACGACGGCCAGUGCCAAGUUCGGAUCGACGCUCGACUCUAGAGGAUCCCGGUAC

### Genetic and Pharmacological Perturbations for Live-Cell Imaging

For RNase H1 overexpression, HeLa cells were transduced with lentivirus encoding wild-type RNase H1 or with control lentivirus for 10-12 h, selected with 2 μg/mL puromycin for 2-3 d, and reseeded in 96-well PhenoPlates before sensor transfection. RNase H1 knockdown cells were generated using the corresponding shRNA lentivirus and selected in parallel. Cells expressing PYP3R-dRNH1 WKKD or its BFP-tagged counterpart were stained and imaged under the same conditions used for the D210N sensor. For pharmacological perturbations, cells were treated with 1 μM triptolide for 60 min, 1 μM DRB for 60 min, or 5 mM hydroxyurea for 6 h before imaging. For washout experiments, DRB-containing medium was removed, cells were washed with pre-warmed medium, and fluorescence was recorded after a 120-min recovery in drug-free medium.

### Live-Cell Imaging at Reporter and Endogenous Genomic Loci

For LacO reporter experiments, U2OS-LacO-TRE cells were co-transfected with plasmids encoding mCherry-LacI and PYP3R-dRNH1-BFP. Transcription was induced with 500 ng/mL doxycycline, and YOCNB fluorescence at the mCherry-LacI-marked locus was monitored at 0, 5, 30, 60 and 90 min after induction. For endogenous-locus imaging, HeLa cells (1.2 × 10^4^ cells per well) were co-transfected with 0.07 μg of an APOE- or FUS-targeting Pepper-sgRNA/dCas9 plasmid, 0.03 μg miniCMV-tdTomato-tDeg, and 0.1 μg PYP3R-dRNH1 or PYP3R-dRNH1-BFP. Twelve hours later, cells were incubated with 2 μM YOCNB and 2 μM MitoTracker for 40 min, counterstained with Hoechst, and imaged using a high content screening system. Two independent sgRNAs were analyzed for each locus.

### Immunofluorescence (IF) and staining with GFP-dRNH1

Following live-cell imaging with the YOCNB probe, cells in 96 well PhenoPlates were immediately processed for IF (19). Cells were washed once with PBS, fixed with ice cold 100% methanol for 10 min at –20 °C, permeabilized with 0.25% Triton X 100 in PBS for 15 min at room temperature, and blocked with 3% BSA in PBS for 1 hour at 37 °C. Primary antibodies, anti RNA:DNA hybrid (S9.6, Sigma Aldrich, MABE1095, 1:200), anti γH2AX (Thermo Fisher Scientific, BLR053F, 1:100), and anti HP1 (Sigma Aldrich, SAB4500986, 1:100), anti-nucleolus (Servicebio, GB112016-50, 1:100), anti-H3K4me3 (Active Motif, 61379, 1:100), anti-H3K27ac antibodies (Active Motif, 39685, 1:100), were diluted in block buffer and applied to the cells for overnight incubation at 4 °C. After three PBS washes, cells were incubated for 1 h at 37 °C with Cy3 conjugated secondary antibodies (goat anti mouse, Sigma Aldrich, AP124C; goat anti rabbit, Sigma Aldrich, AP132C) diluted 1:200 in PBS containing 0.05% Tween 20 (PBST). Nuclei were counterstained with 5 ng/mL DAPI, and plates were stored in PBS at 4 °C and imaged within 24 h. For nucleoplasmic measurements, Cy3-positive nucleolar regions were segmented to generate nucleolar masks, which were subtracted from the DAPI-defined nuclear regions before calculation of mean nucleoplasmic YOCNB fluorescence intensity. Spatial relationships between YOCNB and H3K4me3 or H3K27ac signals were evaluated by line-scan analysis in ImageJ.

For experiments using GFP tagged probes (GFP dRNH1, GFP HBD, GFP 3HBD) (10,11,20), cells were seeded in 96 well PhenoPlates and transfected with 0.1 μg/well of ATTO 590 labeled nucleic acids (hybrid, dsRNA, ssDNA, or ssRNA) using Lipofectamine 3000. After 3 h, cells were washed, replenished with fresh medium, and cultured for an additional 3 h. Cells were then fixed with ice cold methanol, permeabilized with 0.25% Triton X 100, and blocked with 3% BSA. Purified GFP tagged proteins were diluted in blocking buffer to a final concentration of 18 nM and applied to the fixed cells for 1.5 h at 37 °C. After three washes with PBST, nuclei were counterstained with DAPI. Cells were imaged using a confocal high content system.

### Nascent RNA Labeling with 5-Ethynyluridine (5-EU)

HeLa cells were seeded in 96-well PhenoPlates and transfected with the appropriate plasmid. After 24 h, transcription was inhibited by treating cells with 1 μM triptolide for 60 min at 37 °C. For simultaneous visualization of R loops and nascent RNA, cells were first incubated with 2 μM YOCNB and 2 μM MitoTracker Deep Red FM in DMEM for 20 min at 37 °C. Subsequently, nascent RNA was labeled by adding 1 mM 5 ethynyluridine (5 EU) to the medium for an additional 20 min (21). Cells were then immediately fixed with ice cold 100% methanol for 10 min at –20 °C, permeabilized with 0.25% Triton X 100 in PBS for 15 min at room temperature, and processed for click chemistry using the Cy3 azide (MCE, HY-D1051). Briefly, cells were incubated with the reaction cocktail containing Cy3 azide for 30 min at room temperature in the dark. After three washes with PBS, nuclei were counterstained with 5 ng/mL DAPI. Plates were stored in PBS at 4 °C and imaged within 24 h.

### Electrophoretic Mobility Shift Assay (EMSA)

A 6% native polyacrylamide gel (acrylamide:bis acrylamide = 29:1) was prepared in 1× TBE buffer. The gel was pre equilibrated by pre running at 100 V for 30 min at 4 °C. For binding reactions, purified protein variants (HBD, 3HBD, or dRNH1) were serially diluted in binding buffer (25 mM Tris HCl pH 7.5, 50 mM KCl, 10 mM EDTA, 1 mM DTT, 50 µg/mL BSA, 5% glycerol). Each 20 µL reaction contained a fixed amount (1 nM) of ATTO590-labeled nucleic acid substrate (ssDNA, ssRNA, dsRNA, or hybrids) and increasing concentrations (50, 100, and 500 nM) of the respective protein. Reactions were incubated at 37 °C for 30 min in the dark. After incubation, samples were loaded onto the pre equilibrated gel. Electrophoresis was performed at 100 V for 30 min in 0.5× TBE buffer at 4 °C. Fluorescent protein nucleic acid complexes were visualized directly using a fluorescence gel imaging system (22).

### R-ChIP (inactive RNase H1-based chromatin immunoprecipitation)

HeLa cells were transfected to express either FLAG-dRNH1 GFP or FLAG-3HBD GFP using Lipofectamine 3000 and cultured for 48 h (23). Cells were fixed with 1% formaldehyde for 10 min, the reaction was quenched with 0.125 M glycine, and the cells were harvested. Nuclei were isolated using cell lysis buffer (10 mM NaCl, 10 mM Tris HCl pH 8.0, 0.5% NP 40, and protease inhibitors) and lysed in nuclei lysis buffer (50 mM Tris HCl pH 8.0, 10 mM EDTA, 1% SDS). Chromatin was sheared by sonication (180 W, 4 min, 4 °C) and diluted 10 fold with dilution buffer (50 mM Tris HCl pH 8.0, 1% Triton X 100, 2 mM EDTA, 150 mM NaCl). Chromatin extracts were incubated overnight at 4 °C with anti FLAG magnetic beads. The beads were washed with washing buffer (0.15 M NaCl, 50 mM Tris-HCl pH 7.4), and bound complexes were eluted with 1% SDS/0.1 M NaHCO. Cross links were reversed by incubation with Proteinase K (55 °C, 1 h; 65 °C, overnight), followed by RNase A treatment and column purification. Libraries were prepared using a strand specific kit (Vazyme ND620) and sequenced for downstream analysis.

### CUT&Tag and Sequencing Data Analysis

CUT&Tag was performed using 1 × 10^5^ whole HeLa cells per sample with the Hyperactive Universal CUT&Tag Assay Kit for Illumina (Vazyme, TD904) according to the manufacturer’s instructions, without nuclear isolation. Cells were collected 36-48 h after transfection; for the complete-sensor condition, YOCNB was applied before harvest. FLAG CUT&Tag used 1 μg anti-FLAG antibody (Abmart, F1084), and S9.6 CUT&Tag used 1 μg S9.6 antibody (Active Motif, 65983), followed by anti-mouse IgG (Yeasen, 33201ES60; 1:100). Libraries were prepared with Vazyme Illumina-compatible adapters (TD202), amplified for 15 PCR cycles, and subjected to high-throughput sequencing.

### S9.6 CUT&RUN-qPCR

U2OS-LacO-TRE cells were left untreated or exposed to 500 ng/mL doxycycline and harvested at 5 × 10^5^ cells per sample. CUT&RUN was performed on whole cells using the Hyperactive Universal CUT&RUN Assay Kit (Vazyme, HD103) without nuclear isolation. Spike-in DNA and 1 μg S9.6 antibody (Active Motif, 65983) were added to each sample. Following pA/G-mediated fragmentation for 1 h on ice, released DNA was purified and analyzed by real-time quantitative PCR (qPCR) using primer pairs targeting the CFP and MS2 reporter regions. Enrichment was normalized to the corresponding spike-in signal and expressed relative to the untreated control.

### In Vitro Spectroscopic and Fluorescence Characterization

Purified PYP3R dRNH1 was concentrated using an ultracentrifugal filter device (Sigma, UFC503008, 30 kDa) and then, together with the fluorescent ligand YOCNB, was diluted in HEPES buffer (20 mM, pH 7.4, containing 150 mM NaCl) to final concentrations of 3 µM for PYP3R dRNH1 and 2 µM for YOCNB. After incubation at 25 for 5 h, absorption spectra were recorded for the protein alone, ligand alone, and their mixture.

For fluorescence measurements, a mixture of PYP3R dRNH1 and YOCNB was pre incubated at 25 °C for 6 h, then diluted 1:5 in HEPES buffer. The pre formed protein–ligand complex was mixed 1:1 with 200 nM nucleic acid substrates (ssDNA, ssRNA, dsDNA, dsRNA, or RNA-DNA hybrid) and incubated for 30 min at 25 °C. Fluorescence emission spectra (excitation 470 nm, emission 488–580 nm, 1 nm intervals) were acquired using a black microplate reader.

### RNA extraction and reverse-transcription quantitative PCR (RT-qPCR)

Total RNA was extracted from HeLa or U2OS cells using TRIzol RNA Isolation Kit (Life Technologies, USA) and reverse-transcribed into cDNA with the HiScript® III RT SuperMix Kit (Vazyme, Nanjing, China) according to the manufacturer’s instructions. Gene-specific primers for RT-qPCR were synthesized by Sangon Biotech (Shanghai, China) and are listed in Supplementary Table 3. Quantitative real-time PCR was performed on a QuantStudio 1 Real-Time PCR System (ThermoFisher, USA) using 2× Universal SYBR Green Fast qPCR Mix (Vazyme, Nanjing, China). Relative gene expression levels were calculated using the ΔΔ^Ct^ method, with GAPDH used as an internal control.

### Image Processing and Quantitative Analysis

Confocal images were acquired using a high content screening system (Opera Phenix Plus, PerkinElmer). Images were processed and analyzed with Harmony software (version 4.9). Nuclei were segmented based on DAPI or Hoechst staining, and subcellular regions were defined using the relevant fluorescence markers. For R loop quantification, nuclear regions were outlined using the built in software of the high content analysis system, and the mean YOCNB fluorescence intensity within nuclei was calculated.

Co-localization analysis was performed using the line profile function in ImageJ, with results presented in graphical form. Background subtraction and intensity thresholds were applied uniformly to all images within each experiment.

### R-ChIP-seq and CUT&Tag data processing and analysis

R-ChIP-seq data have been deposited in the Gene Expression Omnibus (GEO) under accession number GSE325866. Clean reads were mapped to the human reference genome (hg38) using Bowtie2 (24). PCR duplicates and low-quality alignments (MAPQ < 30) were filtered out using SAMtools (25). Peak calling was performed using MACS3 (26) with default parameters. Global visualization of R-loop distribution was performed using deepTools (27).

FLAG and S9.6 CUT&Tag data have been deposited in GEO under accession number GSE347561. FLAG and S9.6 CUT&Tag reads were aligned and filtered using the same Bowtie2 and SAMtools workflow described above. CUT&Tag peaks were called using MACS3, and metagene profiles, heatmaps, and genome-browser tracks were generated using deepTools, with spike-in normalization applied where indicated.

### Data visualization and statistical analysis

All experiments were independently repeated at least three times. For each independent biological replicate, at least 30 nuclei were analyzed per condition. Data are presented as box plots showing the median (center line) and the minimum and maximum values (whiskers), unless otherwise stated. Individual nuclei are displayed in the plots where indicated, and the hierarchical structure of the data was accounted for using nested analyses or mixed-effects models, with experimental condition treated as a fixed effect and independent biological replicate treated as a random effect. For assays yielding one summary value per experiment, statistical analyses were performed using independent biological replicates as the units of analysis. Technical replicates were averaged before statistical testing. The numbers of independent biological replicates (N) and analyzed cells or nuclei (n), together with the statistical tests used and any corrections for multiple comparisons, are specified in the corresponding figure legends. All statistical tests were two-sided, and a P-value < 0.05 was considered significant. Data visualization and statistical analyses were performed using GraphPad Prism 10.1.2 and Origin 2017, whereas chemical structures were prepared using ChemDraw 18.0.

## Results

### Comparative analysis of RNase H1 domains reveals superior R-loop binding by full-length dRNH1

RNase H1 comprises two critical domains: the RNA-DNA hybrid catalytic domain (HC) and the hybrid-binding domain (HBD). Studies have shown that the HBD is essential for recognizing R-loops and mediating the binding of RNase H1 to hybrids (28,29). Consequently, many previous studies have employed the HBD alone or in tandem for R-loop detection (11,30). In this study, to compare R-loop binding efficiency, we engineered three distinct protein constructs incorporating different domains of RNase H1 (Fig. 1B), which included GFP-dRNH1 (catalytically inactive full-length RNase H1), GFP-HBD, and GFP-3HBD (containing three tandem HBDs) (Fig. S1). To evaluate the specificity of the three engineered proteins for imaging RNA-DNA hybrids, HeLa cells were transfected with ATTO 590-labeled oligonucleotides, including single-strand DNA (ssDNA), single-strand RNA (ssRNA), double-strand RNA (dsRNA) and hybrids, which were validated by RNase H digestion to ensure structural integrity prior to use (Fig. 1C) (31,32). Following transfection and methanol fixation, the cells were incubated with GFP-dRNH1, GFP-HBD, or GFP-3HBD as probes. All transfected oligonucleotides formed visible foci within the cells (Fig. 1D). Notably, GFP-dRNH1 demonstrated superior specificity for R-loops compared to the other constructs (Fig. 1E). It bound robustly to the transfected hybrids, whereas substantially weaker signals were observed with ssDNA, ssRNA, or dsRNA under the same conditions (Fig. 1D, E). In contrast, GFP-HBD did not bind to any of the ATTO 590-labeled oligonucleotides (Fig. 1E; Fig. S2A). GFP-3HBD exhibited binding to hybrids, with a co-localization signal weaker than that of GFP-dRNH1. Furthermore, GFP-3HBD also displayed moderate, non-specific binding to ssRNA and dsRNA oligonucleotides (Fig. 1E; Fig. S2B).

Moreover, we validated these findings using an electrophoretic mobility shift assay (EMSA) to quantitatively assess protein-nucleic acid interactions (22). As expected, the EMSA results corroborated our findings that GFP-dRNH1 and GFP-3HBD, but not GFP-HBD, formed complexes with the hybrid substrate (Fig. 1F). While non-specific binding occurred at high protein concentrations, GFP-dRNH1 maintained the highest specificity (Fig. S2C-E). In addition, molecular simulations revealed that the binding pocket of GFP-dRNH1 and GFP-3HBD can readily accommodate and wrap the hybrids (Fig. 1G), and the docking score results indicated that GFP-dRNH1 binds to hybrids with the highest specificity (Fig. S2F) (33). This favorable binding conformation correlated with the superior specificity observed in our experimental assays.

Comparative analysis of genomic DNA enriched by Flag-tagged dRNH1 versus 3HBD from HeLa cells showed a pronounced disparity in capture efficiency (23,34). Across gene bodies, while dRNH1 and 3HBD exhibited similar distribution patterns, the enrichment signal for dRNH1 was significantly stronger (Fig. 1H). Consistently, genes exhibiting greater enrichment with dRNH1 substantially outnumbered those enriched with 3HBD (Fig. 1I). Together, these results demonstrate the superior binding specificity and enrichment efficiency of the full-length dRNH1 module.

### In vitro validation of a fluorogenic YOCNB probe for specific R-loop recognition

The second component of the system, the fluorogenic probe YOCNB, was synthesized and structurally confirmed by ¹H NMR spectroscopy (Fig. S3). To verify the binding capacity of PYP3R-dRNH1 to YOCNB in vitro, we expressed and purified PYP3R-dRNH1 from E. coli BL21(DE3) cells using Ni-affinity chromatography (Fig. S4). We first measured the absorption spectra to confirm the interaction between PYP3R-dRNH1 and YOCNB (Fig. 2A). Free YOCNB (red line) exhibited absorption bands at ∼480 nm and ∼300 nm, with lower overall absorbance. Free PYP3R-dRNH1 (black line) showed a characteristic protein absorption peak at ∼280 nm (35). Notably, the binding between PYP3R-dRNH1 and YOCNB (blue line) significantly altered the absorption profile: the characteristic YOCNB absorption peak was accompanied by a distinct shoulder peak at ∼460 nm. Concurrently, the PYP3R-dRNH1 peak markedly increased in intensity and underwent a slight red shift. These spectral changes are indicative of PYP3R-ligand complex formation, confirming the successful generation of a fluorogenic probe consisting of the PYP3R-dRNH1 / YOCNB complex.

**Fig. 2.**
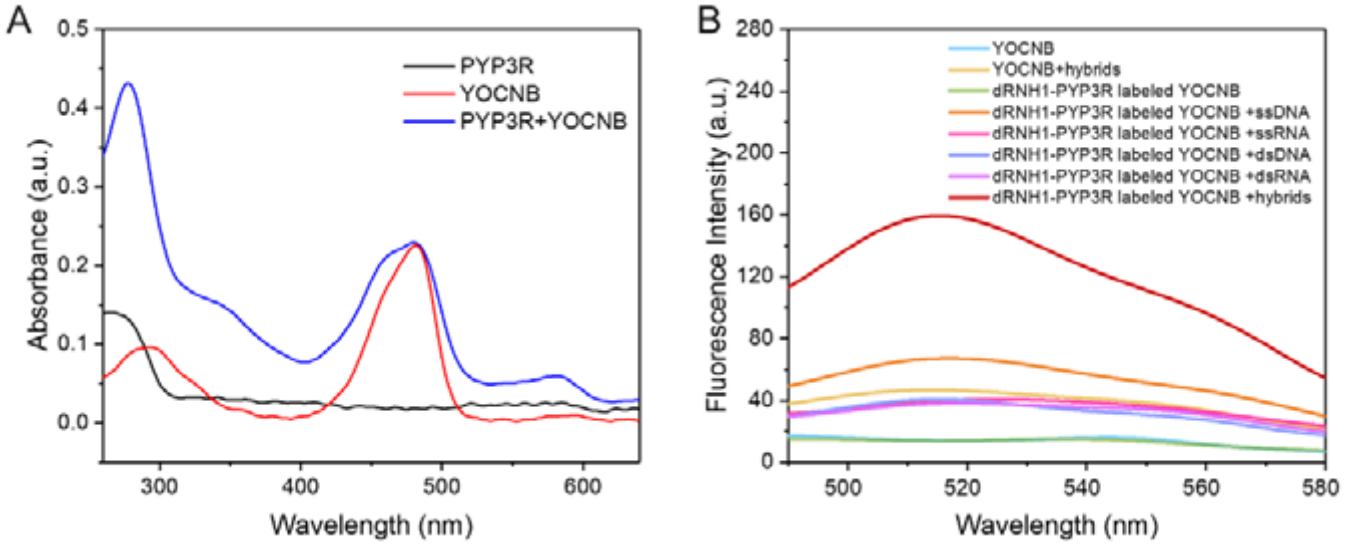
In vitro characterization of the YOCNB-PYP3R-dRNH1 fluorogenic probe. (A) Absorption spectra of free YOCNB (red line), free PYP3R-dRNH1 (black line), and the YOCNB-PYP3R-dRNH1 complex (blue line). (B) Fluorogenic detection of RNA-DNA hybrids using the YOCNB PYP3R-dRNH1 complex. Fluorescence emission spectra of YOCNB (alone or in complex with PYP3R-dRNH1) were recorded after incubation with hybrids, ssDNA, ssRNA, dsDNA, or dsRNA (excitation at 470 nm).

Subsequently, to test the binding specificity of the fluorogenic probe (PYP3R-dRNH1/YOCNB complex), we performed a fluorescence assay with various nucleic acid substrates (Fig. 2B). As expected, free YOCNB exhibited negligible background fluorescence both in the presence and absence of RNA-DNA hybrids. Moreover, the assembled probe (PYP3R-dRNH1 bound to YOCNB) exhibited minimal background fluorescence, generating only basal fluorescence levels when incubated with ssDNA, ssRNA, dsDNA, or dsRNA, indistinguishable from background. However, a strong fluorescent signal was observed only when the assembled probe was incubated with RNA-DNA hybrids. This pronounced turn-on fluorescence, specifically induced by hybrids, confirms the probe’s selective recognition of R-loop structures.

### A bimodal sensor for live-cell imaging of endogenous R-loops

For live-cell R-loop visualization, a previous method has employed transient expression of the 3HBD-GFP fusion protein (11). However, we observed that the R-loop signal intensity correlated directly with the amount of transfected plasmid, even under identical treatment conditions. This plasmid dose-dependent response suggested that use of 3HBD-GFP or dRNH1-GFP itself introduced significant variability, rendering this approach insufficiently rigorous for quantitative analysis (Fig. S5A, B). Using dRNH1-GFP, changes in nuclear GFP intensity following BRCA1 or SETX depletion were apparent only at higher plasmid amounts, whereas no such trend was observed at lower amounts (Fig. S5C-E). To overcome this limitation, we developed a bimodal sensor system for high-throughput R-loop imaging, combining the YOCNB probe with the PYP3R-dRNH1 fusion protein (16). This fusion protein consists of a photoactive yellow protein receptor variant (PYP3R) and the R-loop binding domain dRNH1 (Fig. 3A). In this design, dRNH1 directs specific localization to nuclear R-loops, tethering PYP3R to these sites. Importantly, increasing the amount of transfected PYP3R-dRNH1-BFP plasmid did not significantly alter nuclear YOCNB intensity, indicating that the imaging readout is largely independent of sensor expression over the tested range (Fig. S5F, G). Upon addition, YOCNB is captured by PYP3R, and its oxazole yellow (YO) moiety becomes fluorescent upon binding to RNA-DNA hybrids via intercalation.

**Fig. 3.**
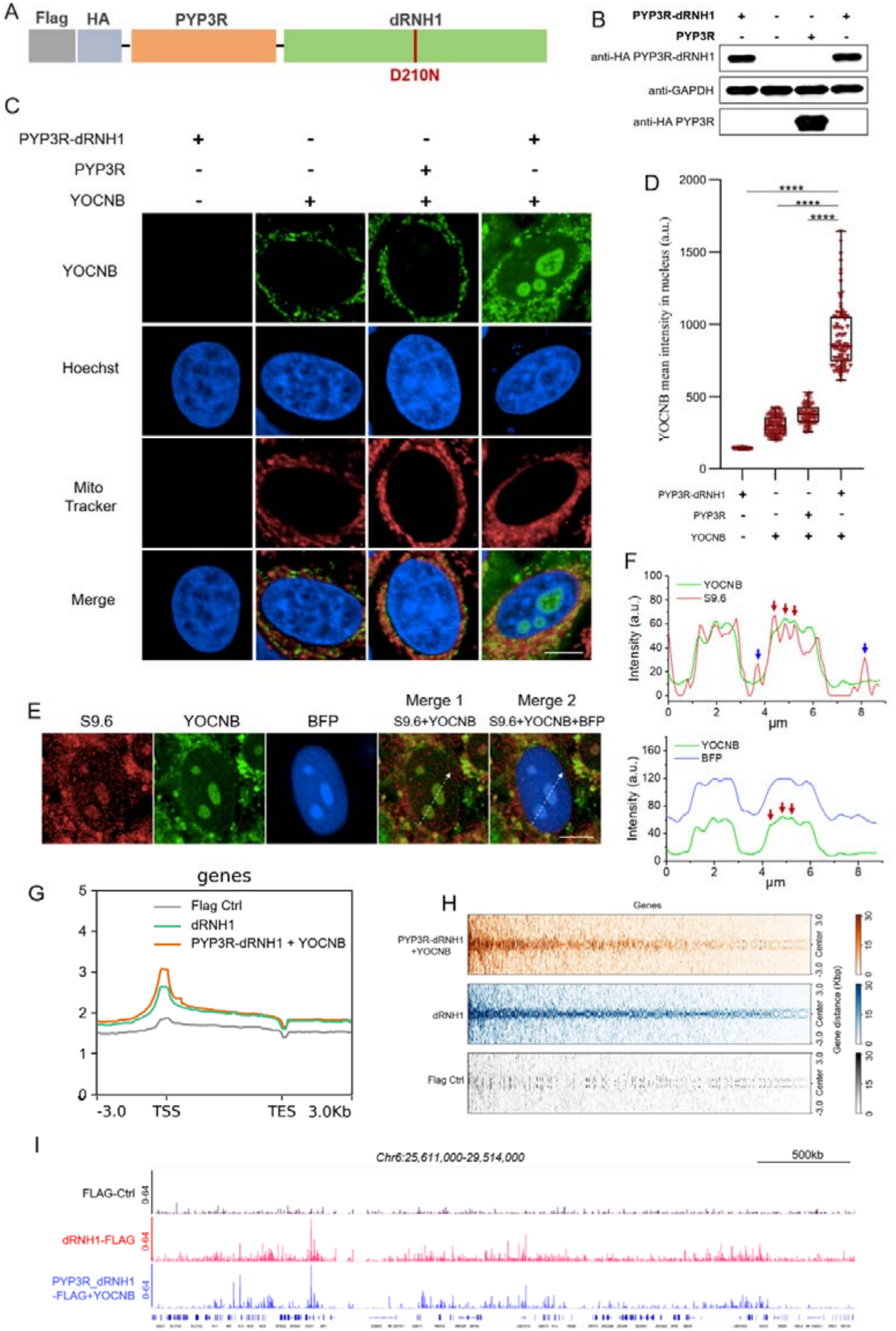
Validation of the PYP3R-dRNH1/YOCNB sensor for live-cell R-loop detection. (A) Schematic illustration of PYP3R-dRNH1 fusion protein construct. Flag, Flag-tag; HA, HA-tag; PYP3R, YOCNB receptor; dRNH1, RNase H1 D210N mutant. (B) Western blot analysis of HeLa cells transfected with an empty plasmid or plasmids encoding PYP3R-dRNH1 or PYP3R. (C) Live-cell imaging of R-loops in HeLa cells transfected with empty plasmid or plasmids encoding PYP3R-dRNH1 or PYP3R. Scale bar, 5 μm. (D) Quantification of mean YOCNB intensities in the nucleus. P-value calculated using the two-sided Mann-Whitney U-test. Numbers of cells analyzed (n) are indicated from left to right: 108, 89, 111, and 80. (E and F) Co-localization analysis of R-loop signals in methanol-fixed HeLa cells. Cells expressing PYP3R-dRNH1-BFP were subjected to live-cell R-loop imaging with YOCNB, followed by fixation and immunostaining using the S9.6 antibody. (E) Single-channel and merged images (S9.6, magenta; YOCNB, green; PYP3R-dRNH1-BFP, blue). Scale bar, 5 μm. (F) Line-scan analysis between S9.6 and YOCNB (top) and PYP3R-dRNH1-BFP and YOCNB (bottom). Red arrows indicate YOCNB signal peaks; Blue arrows indicate S9.6 without YOCNB or distinct PYP3R-dRNH1-BFP peaks. (G) Metagene profiles of CUT&Tag signals for FLAG control, FLAG-dRNH1, and FLAG-PYP3R-dRNH1 + YOCNB across gene bodies, extending from 3 kb upstream of the transcription start site (TSS) to 3 kb downstream of the transcription end site (TES). (H) Heatmaps showing the corresponding CUT&Tag signal distributions of FLAG control, FLAG-dRNH1, and FLAG-PYP3R-dRNH1 + YOCNB across gene bodies. (I) Representative genome browser tracks showing CUT&Tag signals for FLAG control, FLAG-dRNH1, and FLAG-PYP3R-dRNH1 + YOCNB at selected genomic regions.

Following sensor design, we optimized YOCNB and MitoTracker concentrations and probe incubation time. These experiments identified 2 µM YOCNB and 2 µM MitoTracker with a 40 min incubation as optimal conditions for robust nuclear contrast (Fig. S6A-F). Using these optimized conditions, western blotting confirmed the expression of PYP3R-dRNH1 and PYP3R in HeLa cells (Fig. 3B), and live-cell imaging revealed a clear nuclear fluorescence signal with notable nucleolar enrichment (Fig. 3C, D), consistent with the enrichment of R-loops at transcriptionally active regions. To confirm that the signal specifically depended on R-loop recognition, we performed a critical control in which cells transfected with a plasmid encoding PYP3R-dRNH1 showed a strong nuclear signal upon YOCNB incubation, whereas cells transfected with empty vector or with PYP3R alone (lacking the dRNH1 module) showed low fluorescence (Fig. 3C, D). Together, these results demonstrate that the PYP3R-dRNH1/YOCNB system is effective for endogenous R-loop imaging in living cells.

We next assessed the general applicability of the sensor in U2OS cells, which exhibited nuclear staining patterns and distinct nucleolar fluorescence enrichment similar to those in HeLa cells (Fig. S7A, B and E). This confirmed that the live-cell sensor is compatible with multiple cell lines. Importantly, YOCNB fluorescence was detected only in HeLa or U2OS cells transfected with the plasmid encoding PYP3R-dRNH1-BFP, and not in cells transfected with PYP3R alone or in untransfected cells (Fig. S7C, D, F and G). Importantly, the hybrid-binding-deficient WKKD mutant produced significantly lower nuclear YOCNB intensity than the D210N sensor (Fig. S7H-K), demonstrating that signal generation depends on the hybrid-recognition function of dRNH1. In addition, MitoTracker co-incubation modestly improved nuclear signal contrast under the selected imaging conditions (Fig. S6A-D). This requirement is consistent with prior reports for the cationic hydrophobic molecule probe, wherein MitoTracker is proposed to saturate mitochondria, thereby preventing non-specific accumulation of the lipophilic YOCNB probe and improving nuclear signal specificity (36-38).

The S9.6 antibody is a widely used benchmark for R-loop detection (7). To validate the live-cell sensor, we performed a co-localization analysis comparing its signal with that of S9.6 antibody. HeLa cells expressing PYP3R-dRNH1-BFP were first labeled using the YOCNB probe to capture R-loops in their native state. Subsequently, the same cells were fixed and immunostained with S9.6 antibody. We observed a spatial correspondence between the YOCNB and S9.6 signal patterns, confirming that the live-cell sensor reliably identifies endogenous R-loop structures (Fig. 3E, F). In addition, blue arrows indicate S9.6-only peaks lacking corresponding YOCNB or PYP3R-dRNH1-BFP signals, which may reflect nonspecific S9.6 binding consistent with its reported cross-reactivity with dsRNA (39). Notably, while the expressed PYP3R-dRNH1-BFP also co-localized with YOCNB, its signal exhibited higher background and revealed fewer structural details within the signal peaks compared to the complete sensor signal from YOCNB (Fig. 3F). This consistent pattern was also observed in cells expressing the non-fluorescent PYP3R-dRNH1 protein (Fig. S8A, B), further confirming the robustness of the sensor’s localization.

To further evaluate whether the PYP3R-dRNH1/YOCNB system faithfully reports genomic R-loop distributions, we performed Flag CUT&Tag profiling. Metagene analysis showed that both dRNH1 and the complete PYP3R-dRNH1/YOCNB sensor were enriched around transcription start sites distinguished from the Flag control and displayed highly similar signal profiles across gene bodies (Fig. 3G). Global enrichment profiling confirmed comparable genome-wide enrichment patterns for dRNH1 and the sensor (Fig. 3H), and representative regional views showed closely matched peaks across a megabase-scale genomic region (Fig. 3I; Fig. S8C). These results indicate that incorporation of PYP3R and YOCNB does not substantially alter the genomic targeting pattern of dRNH1. A general caveat of catalytically inactive RNase H1-based live-cell detection is that hybrid binding may stabilize R-loops and perturb their turnover. In a complementary S9.6 CUT&Tag analysis, cells expressing dRNH1-GFP or the complete sensor showed modestly elevated R-loop signals relative to the background control. Notably, the complete sensor did not induce greater R-loop accumulation than the conventional dRNH1-GFP probe (Fig. S8D). Together, these data support the genomic fidelity of the live-cell imaging system.

### Live-cell visualization of R-loop dynamics in response to genetic and chemical perturbations

We next applied the sensor to monitor R-loop dynamics in response to genetic perturbation. First, siRNA-mediated knockdown of the R-loop resolution factors SETX or BRCA1 in HeLa cells resulted in a marked accumulation of nuclear R-loop signal, as revealed by live-cell imaging (Fig. 4A, B) (40-42). Successful knockdown (>50% mRNA reduction) was confirmed by RT-qPCR, and we observed a similar increase in cells expressing PYP3R-dRNH1-BFP (Fig. S8E, F). These results establish a clear correlation between depletion of R-loop resolution factors and elevated R-loop levels. Subsequently, we overexpressed wild-type RNase H1, a canonical enzyme that degrades R-loops, in HeLa cells. Live-cell imaging revealed a significant decrease in R-loop signal compared to controls (Fig. 4C, D; Fig. S8G). Conversely, knockdown of RNase H1 using shRNA caused a significant increase in R-loop fluorescence (Fig. 4E, F; Fig. S8H). These reciprocal changes provide strong, complementary evidence that our sensor specifically reports on cellular R-loop levels.

**Fig. 4.**
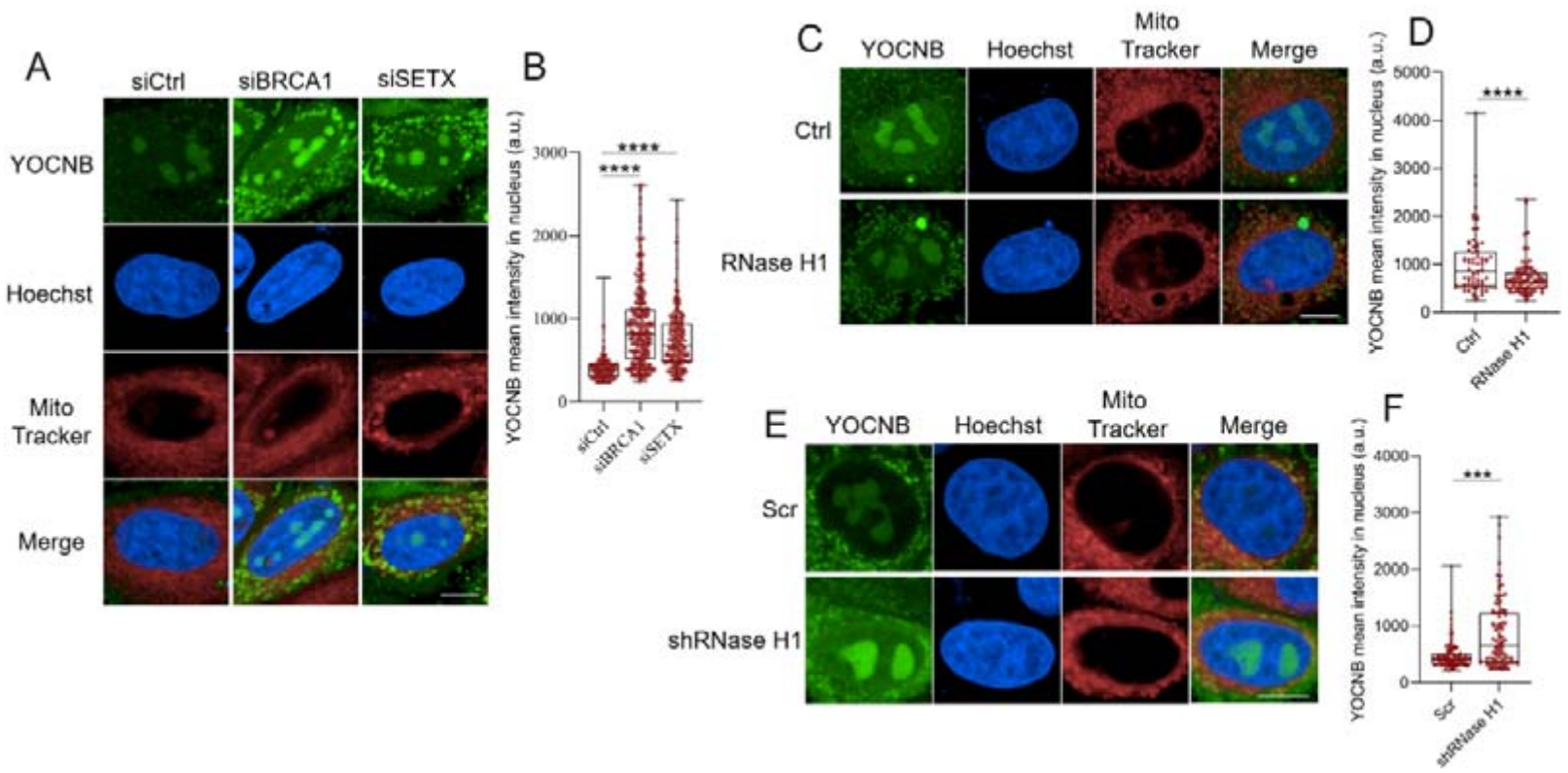
Validation of the live-cell R-loop sensor through genetic perturbation of R-loop metabolism. Live-cell imaging (A) of R-loops in BRCA1- or SETX-depleted HeLa cells and quantification (B) of mean YOCNB intensity in the nucleus. Scale bar, 5 μm. Numbers of cells analyzed (n) are indicated from left to right: 301, 261, and 277. (C) Live-cell imaging of R-loops in HeLa cells overexpressing wild-type RNase H1 and (D) quantification of mean YOCNB intensity in the nucleus. Scale bar, 5 μm. From left to right, n=77, 83. Live-cell imaging (E) of R-loops in HeLa cells with shRNA-mediated RNase H1 knockdown and quantification (F) of mean YOCNB intensity in the nucleus. Scale bar, 5 μm. From left to right, n=112, 98.

R-loops are highly enriched in the nucleolus (43,44), we next tested whether the sensor could also quantify R-loop changes specifically within the nucleoplasm. Anti-nucleolus antibody was used to define nucleolar masks, which were excluded before quantification of YOCNB signals in the nucleoplasm. Depletion of either BRCA1 or SETX significantly increased nucleoplasmic YOCNB fluorescence relative to the siRNA control (Fig. S9A, B). Conversely, overexpression of wild-type RNase H1 significantly reduced the YOCNB signal in nucleoplasm (Fig. S9C, D). Thus, the sensor reports biologically expected changes both across the entire nucleus and within the nucleoplasm, demonstrating that its quantitative readout is not solely driven by the strong nucleolar signal.

Given that R-loops formation is closely associated with transcription, we next evaluated the sensor’s response to transcriptional inhibitors that perturb R-loop levels. Treatment of HeLa cells with 1 μM triptolide for 60 min suppressed transcription and reduced RNA-DNA hybrid formation, leading to a significant decrease in mean nuclear R-loop signal as quantified by our live-cell sensor (Fig. 5A, B). Similarly, exposure to the reversible inhibitor 5,6-dichlorobenzimidazole-1-β-D-ribofuranoside (DRB) markedly reduced R-loop signal compared to untreated cells (Fig. 5C, D). Notably, following DRB washout and a 120 min recovery period, R-loop levels recovered to those observed in untreated controls, demonstrating the sensor’s ability to monitor dynamic changes. The more modest reduction in YOCNB signal compared with nascent-RNA labeling likely reflects the fact that YOCNB reports the standing pool of sensor-accessible hybrids, including structures formed before inhibitor exposure and structures with slower turnover, whereas 5-EU labeling captures only newly synthesized RNA over a short interval.

**Fig. 5.**
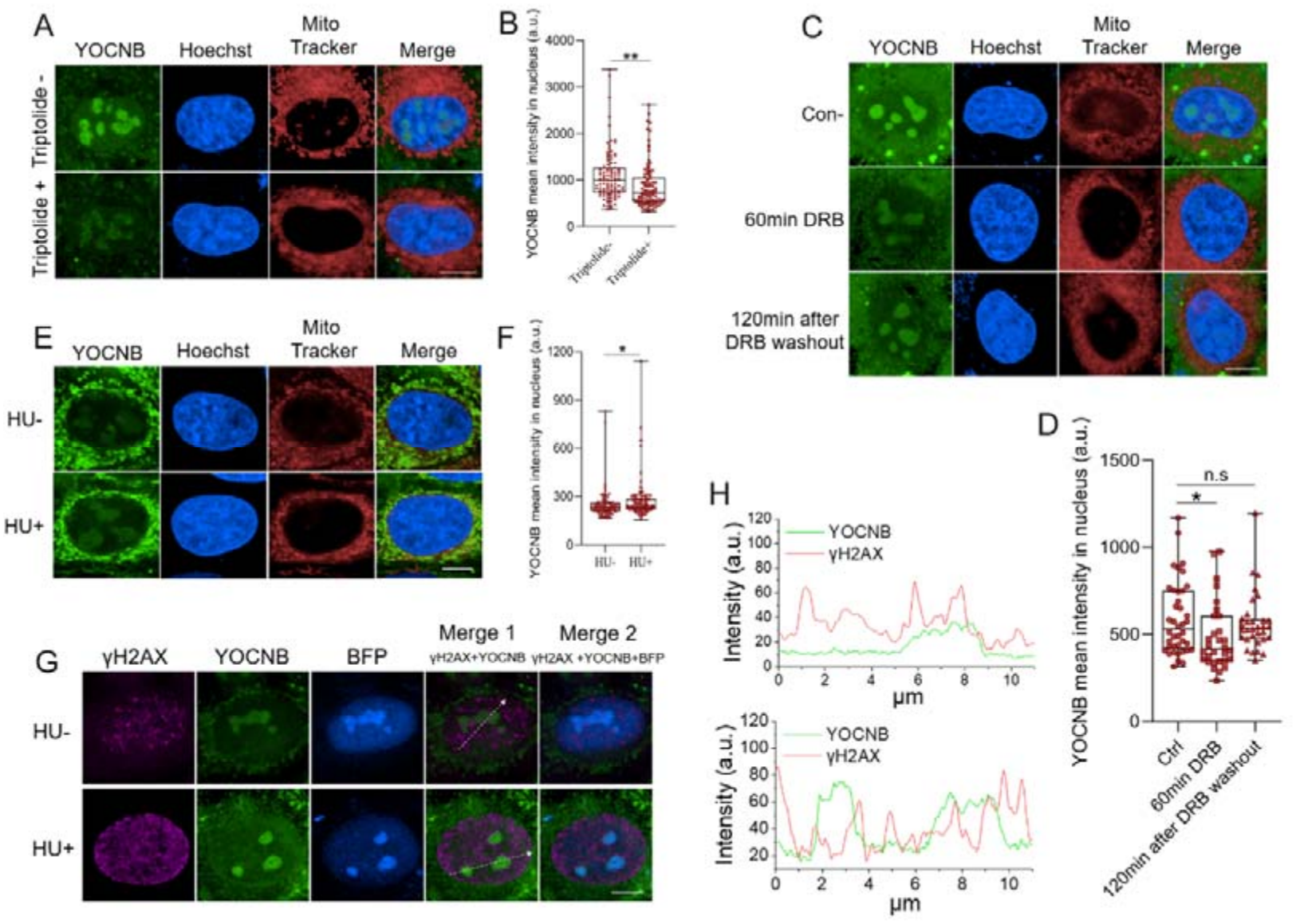
Validation of the live-cell R-loop sensor under transcriptional perturbation and replication stress. Live-cell imaging (A) and quantification (B) of mean fluorescence probe intensity in the nucleus of HeLa cells after 60 min of triptolide treatment. Scale bar, 5 μm. From left to right, n=100, 97. Live-cell imaging (C) and quantification (D) of mean fluorescence probe intensity in the nucleus of HeLa cells after 60 min of DRB treatment, and followed by imaging at 120 min after DRB washout. Scale bar, 5 μm. From left to right, n=40, 30, 32. Live-cell imaging of R-loops in HeLa cells treated with 5 mM HU for 6 h (E) and quantification (F) of mean YOCNB intensity in the nucleus. Scale bar, 5 μm. From left to right, n=922, 920. Correlative imaging analysis of R-loops and the DNA damage marker γH2AX in HU-treated HeLa cells. (G) Representative images of HeLa cells expressing PYP3R-dRNH1-BFP after 6 h of HU treatment. Cells were incubated with YOCNB, fixed, immunofluorescence with anti-γH2AX antibody, and imaged for both YOCNB and γH2AX fluorescence. Scale bar, 5 μm. (H) Line-scan analysis showing spatial proximity between γH2AX and YOCNB. All P-values were calculated using the two-sided Mann-Whitney U-test.

Taken together, these perturbation experiments demonstrate that our live-cell sensor accurately reports changes in endogenous R-loop levels across diverse biological contexts. The sensor’s ability to detect expected changes, whether increases or decreases, in response to specific perturbations, including genetic depletion (siRNA/shRNA), protein overexpression, and pharmacological inhibition, confirms its specificity and reliability. These results underscore its potential as a powerful tool for real-time R-loop detection, screening, and dynamic imaging.

### Live-cell imaging reveals spatial organization of R-loops at active genes and their exclusion from heterochromatin

Hydroxyurea (HU) is known to induce transcription termination defects and genotoxic stress (45). To investigate the relationship between R-loops and DNA damage, we treated HeLa cells with 5 mM HU during live-cell imaging. After 6 hours of HU exposure, nuclear YOCNB intensity showed a modest but significant increase (Fig. 5E, F), indicating that HU-associated stress is accompanied by limited global R-loop accumulation (46). This relatively modest increase may be attributed to compensatory regulation by factors such as SENP6, which modulates the DNA damage response (47). We further examined the spatial relationship between R-loops and DNA damage by co-staining for γH2AX. Microscopic images showed γH2AX foci together with increased YOCNB signal after HU treatment (Fig. 5G). Line-scan analysis revealed that γH2AX and YOCNB peaks were frequently observed in spatial proximity (Fig. 5H), indicating a local association between the two signals without establishing direct co-localization or causality (Fig. S10A) (48).

Given the established link between R-loops and transcription (49), we employed a reporter system to monitor R-loop dynamics at a defined transcriptional locus (50,51). This system uses a U2OS cell line containing a stably integrated LacO array that recruits multimeric mCherry-LacI fusion proteins, thereby enabling direct visualization of the reporter locus. A doxycycline (Dox)-inducible promoter drives transcription through the CFP and MS2 reporter sequences adjacent to the LacO array (Fig. 6A). After Dox addition, YOCNB signal appeared near the marked locus and showed spatial changes over time as transcription proceeded (Fig. 6B; Fig. S10B, C), supporting dynamic detection of transcription-associated R-loops. S9.6 CUT&RUN-qPCR independently validated Dox-dependent R-loop enrichment of more than 40-fold at the MS2 region and more than 100-fold at the CFP regions (Fig. 6C). We further examined two endogenous transcriptionally active loci, APOE and FUS, using a fluorescent CRISPR locus-labeling system (fCRISPR) (52,53). For each locus, YOCNB foci localized near the region marked by two independent sgRNAs (Fig. 6D, E). Together, the reporter-locus, biochemical, and endogenous-locus measurements show that the sensor can localize transcription-associated R-loops at active genomic sites.

**Fig. 6.**
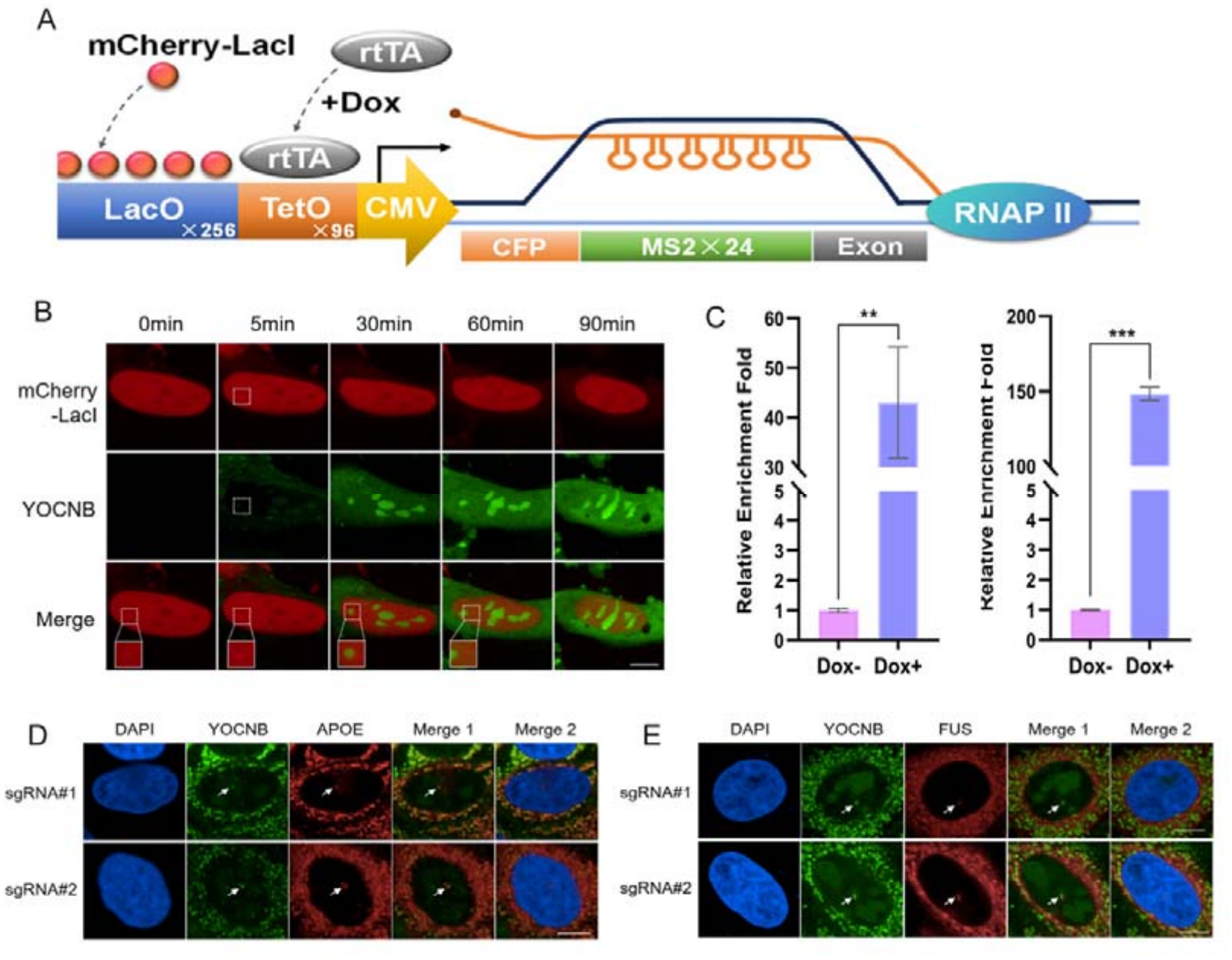
Spatial and functional validation of R-loop sensor specificity in living cells. (A) Schematic representation of the LacO-LacI reporter system (modified). (B) Fluorescence probe signal at an active transcription site, showing images of U2OS-LacO cell lines expressing mCherry-LacI and stained with YOCNB. Scale bar, 5 μm. (C) S9.6 CUT&RUN-qPCR analysis showing Dox-induced R-loop enrichment at the MS2 (left) and CFP (right) reporter regions. P-values were calculated using two-sided unpaired Student’s t-tests. (D, E) Fluorescence images showing YOCNB signals near the endogenous APOE (D) and FUS (E) loci visualized by fCRISPR using two independent sgRNAs for each locus. Arrows indicate the targeted loci. Scale bars, 5 μm.

Nascent RNA can anneal to template DNA to form R-loops (54,55), we reasoned that our sensor should report R-loop levels correlating with nascent transcription. To test this, we labeled nascent RNA with 5-ethynyluridine (5-EU) and stained it with a Cy3 fluorophore for co-localization analysis with R-loop signals. As expected, Cy3-labeled nascent RNA was significantly reduced in transcriptionally suppressed cells, and the signal showed strong co-localization with YOCNB-labeled R-loops (Fig. 7A, B). When analyzed on a per-cell basis, YOCNB and Cy3 intensity showed a stronger positive association in untreated cells than in triptolide-treated cells (Fig. 7C). These results indicated that transcriptional inhibition is accompanied by a corresponding reduction in R-loop levels, further supporting the sensor’s ability to report on transcription-coupled R-loop dynamics.

**Fig. 7.**
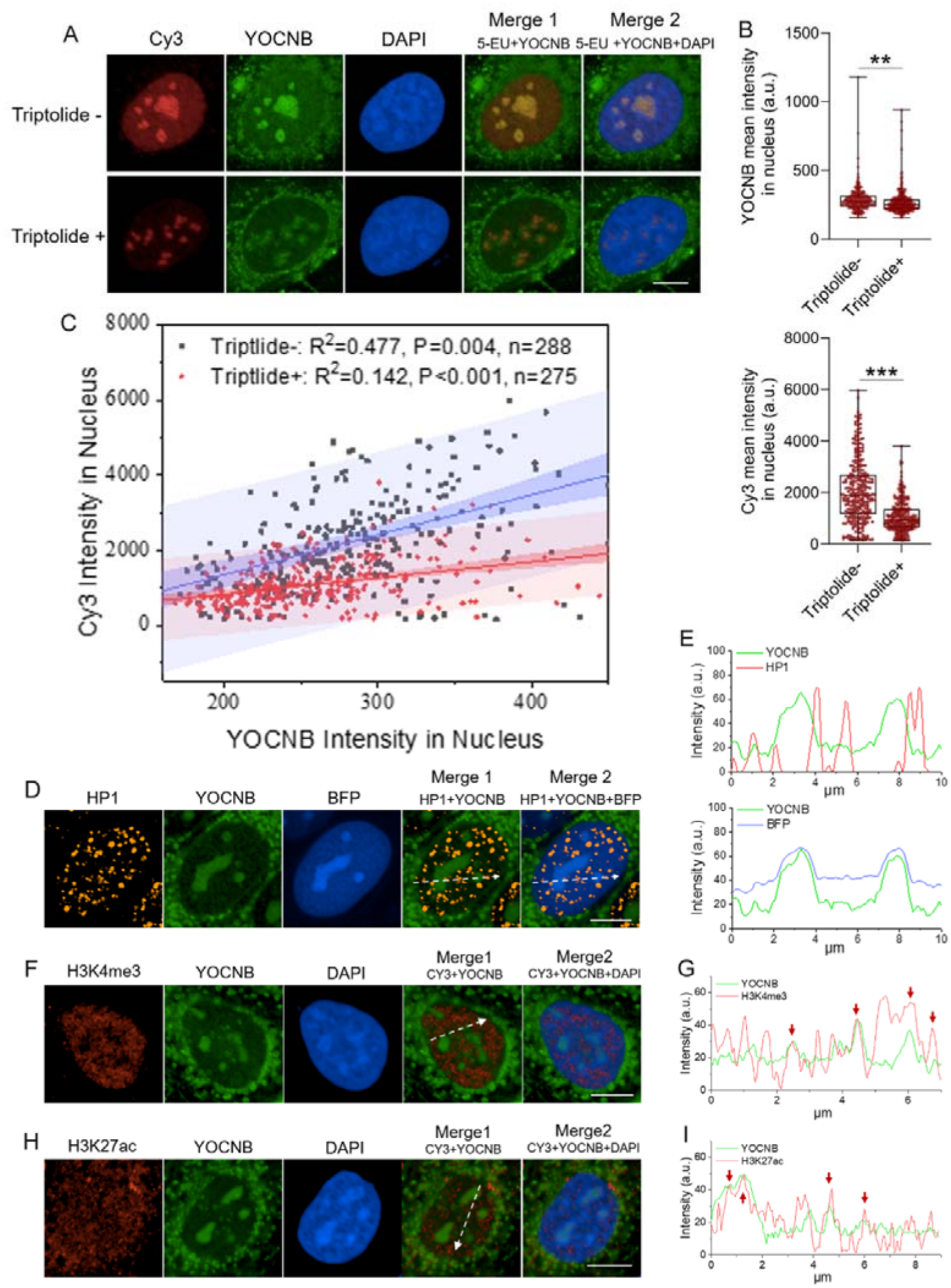
Validation of R-loop detection at transcriptionally active loci and chromatin. (A) Co-localization analysis of R-loops and nascent RNA in HeLa cells. Representative images of nascent RNA (labeled with 5-EU and Cy3-N3) and R-loops (YOCNB) in HeLa cell nuclei, with or without triptolide treatment. Scale bar, 5 μm. (B) Quantification of mean fluorescence intensity of YOCNB (up) and Cy3 (bottom) in the nucleus under both conditions. From left to right, n=290, 281. (C) Scatter plot with linear regression analyzing nascent RNA levels in HeLa cells with or without triptolide treatment. (D) Co-localization analysis of R-loops in methanol-fixed HeLa cells. Cells were transfected with PYP3R-dRNH1-BFP for live-cell imaging and immunostained with anti-HP1 antibody. Single-channel and merged images are shown (HP1, orange; YOCNB, green; PYP3R-dRNH1-BFP, blue). Scale bar, 5 μm. (E) Line-scan analysis demonstrating mutually exclusive signals between HP1 and YOCNB (up) and the overlap between PYP3R-dRNH1-BFP and YOCNB (bottom). All P-values were calculated using the two-sided Mann-Whitney U-test. (F) Spatial comparison of YOCNB and H3K4me3 signals in HeLa cells expressing PYP3R-dRNH1. Merged images show H3K4me3 (red), YOCNB (green), and DAPI (blue). Scale bar, 5 µm. (G) Line-scan analysis showing the spatial relationship between H3K4me3 and YOCNB signals. (H) Spatial comparison of YOCNB and H3K27ac signals in HeLa cells expressing PYP3R-dRNH1. Merged images show H3K27ac (red), YOCNB (green), and DAPI (blue). Scale bar, 5 µm. (I) Line-scan analysis showing the spatial relationship between H3K27ac and YOCNB signals.

Conversely, R-loops are largely excluded from transcriptionally silent heterochromatin. We tested the spatial relationship between R-loops and heterochromatin protein 1 (HP1), a marker of heterochromatin regions (56,57). Co-staining of HeLa cells with YOCNB and anti-HP1 antibody revealed no overlap between R-loop signals and HP1-enriched domains, and line-scan analysis confirmed this spatial separation (Fig. 7D, E). These observations suggest that R-loop signals are predominantly absent from transcriptionally silent heterochromatin. We then compared YOCNB with H3K4me3 and H3K27ac, chromatin marks associated with active promoters and enhancers, respectively (58,59). Immunofluorescence and line-scan analyses showed partial spatial coincidence of YOCNB peaks with both H3K4me3 and H3K27ac signals (Fig. 7F-I). Comparison of YOCNB-positive foci with the chromatin markers HP1, H3K4me3, and H3K27ac revealed greater colocalization with the active chromatin markers H3K4me3 and H3K27ac than with the heterochromatin marker HP1, consistent with an association between sensor-detected R-loop signals and transcriptionally active chromatin and their limited association with HP1-marked heterochromatic regions (Fig. S10D). Together, these data further support the ability of the live-cell sensor to detect R-loops associated with transcriptionally active chromatin.

### Functional evaluation of candidate R-loop regulators using the live-cell sensor

To test our live-cell R-loop sensor, we surveyed the literature on R-loop-associated proteins (Fig. S11) and selected PTBP1, hnRNPK, and ZNF326, whose direct R-loop-regulatory roles were unestablished (60). Their transcription-associated functions provided a rationale for a focused, exploratory comparison of these three factors using the live-cell sensor. To assess the utility of the sensor for functional evaluation of candidate R-loop regulators, we depleted PTBP1, hnRNPK, or ZNF326 in HeLa cells. Live-cell YOCNB imaging showed no significant change after PTBP1 depletion, whereas depletion of hnRNPK or ZNF326 significantly reduced nuclear YOCNB intensity (Fig. 8A, B). Furthermore, GFP-dRNH1 imaging produced a concordant pattern: PTBP1 depletion had no significant effect, whereas hnRNPK or ZNF326 depletion reduced nuclear GFP signal (Fig. 8C, D). The agreement between the fluorogenic sensor and the conventional GFP-dRNH1 readout supports use of the system for evaluating perturbations that alter cellular R-loop abundance. Moreover, knockdown of each target was confirmed by RT-qPCR (Fig. 8E). Together, these findings suggest that hnRNPK and ZNF326 may act as positive regulators of cellular R-loop abundance under the tested conditions, whereas PTBP1 depletion did not detectable alter R-loop signals under the tested conditions.

**Fig. 8.**
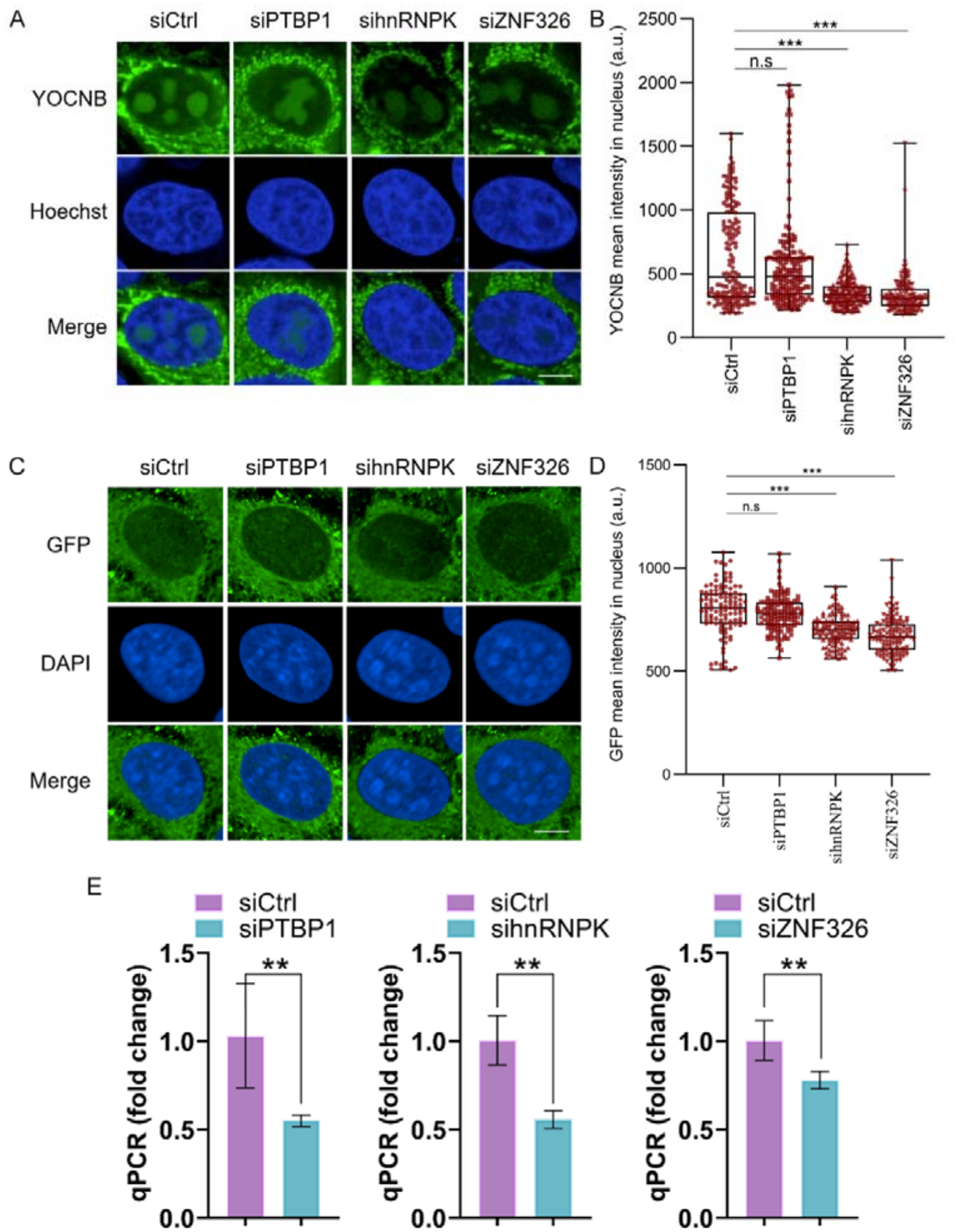
Live-cell imaging identifies regulators of R-loop homeostasis. (A) Functional validation of candidate regulators by live-cell imaging. Images of R-loops (YOCNB, green) in HeLa cells depleted of PTBP1, hnRNPK or ZNF326. Nuclei were stained with Hoechst (blue). Scale bar, 5 μm. (B) Quantification of mean nuclear YOCNB intensity. P-values were calculated using two-sided Mann-Whitney U-tests. Numbers of cells analyzed (n) are indicated from left to right: 163, 175, 147, and 143. (C) Representative fluorescence images of HeLa cells expressing GFP-dRNH1 following depletion of PTBP1, hnRNPK, or ZNF326. Nuclei were stained with DAPI (blue). Scale bar, 5 μm. (D) Quantification of mean nuclear GFP intensity under the indicated conditions. P-values were calculated using two-sided Mann-Whitney U-tests. From left to right, n=113, 126, 119, 122. (E) Validation of knockdown efficiency. RT-qPCR analysis of PTBP1 (left), hnRNPK (middle), and ZNF326 (right) mRNA levels in the HeLa cell samples used for imaging in (A, C). Data were normalized to GAPDH, and P-values were calculated using the two-tailed Student’s t-test.

In conclusion, these results demonstrate that the live-cell sensor faithfully reports endogenous R-loop dynamics. It visualizes R-loops at active transcription sites and reveals their exclusion from inactive, heterochromatic domains. This precise spatial discrimination supports the specificity of the sensor’s specificity for identifying authentic R-loops within the nucleus.

## Discussion

This study presents a novel bimodal fluorogenic sensor for the specific, dynamic, and quantitative visualization of R-loops in living cells. The sensor integrates two functional modules: a high-fidelity recognition module in which catalytically inactive dRNH1 is fused to PYP3R (16,32), and a reporting module based on the synthetic probe YOCNB. Signal generation requires sequential recognition: dRNH1 first targets an RNA-DNA hybrid, YOCNB then binds the locally recruited PYP3R, and fluorescence is activated upon intercalation of the probe into the hybrid. This dual requirement suppresses fluorescence from unbound sensor components. Consistent with this design, nuclear YOCNB intensity remained stable across the tested range of PYP3R-dRNH1-BFP plasmid amounts, thereby reducing the expression-level dependence that compromised quantitative imaging with constitutively fluorescent 3HBD-GFP probes.

The specificity, sensitivity, and biological fidelity of the imaging system were supported by a multi-tiered validation strategy. Initial in vitro characterization and fixed-cell comparative studies supported the superior selectivity of the full-length dRNH1 module. In live-cell applications, we showed that robust fluorescence signal generation was dependent on the presence and functionality of both system components. Cells expressing PYP3R-dRNH1 displayed clear and specific nuclear fluorescence upon addition of the YOCNB probe, whereas PYP3R alone, PYP3R-dRNH1 WKKD, or an empty vector showed only low background fluorescence. Co-localization with the S9.6 antibody provided an orthogonal benchmark for endogenous R-loop detection, confirming that our sensor identifies authentic endogenous R-loop structures. Notably, the conditional activation mechanism improved image quality, including finer resolution of subnuclear detail and significantly lower background, compared to constitutive fluorescent fusions such as PYP3R-dRNH1-BFP. Moreover, FLAG CUT&Tag showed that the complete sensor retained the characteristic genomic distribution of dRNH1, including enrichment around transcription start sites and locus-level profiles that closely matched those of dRNH1. S9.6 CUT&Tag further indicated that the complete system did not cause greater R-loop accumulation than the conventional dRNH1-GFP probe. Importantly, although catalytically inactive RNase H1-based probes may stabilize R-loops, this result suggests that incorporation of the PYP3R/YOCNB module does not introduce detectable additional perturbation beyond that associated with conventional dRNH1-GFP under the conditions tested. Together, these results supported the conclusion that the bimodal architecture improves image contrast without substantially distorting the underlying genomic R-loop landscape.

The strongest evidence for the sensor’s biological relevance came from its expected responses to perturbations that directly influence R-loop metabolism. The system reported increased nuclear R-loop signals after depletion of SETX, BRCA1, or RNase H1, and decreased signals after RNase H1 overexpression or transcriptional inhibition with triptolide or DRB. Recovery of the signal after DRB washout captured the reversible and transcription-coupled nature of R-loop formation (61). At higher spatial resolution, the sensor detected Dox-induced R-loops at a defined LacO reporter and localized R-loop foci at the endogenous APOE and FUS loci. Its signal was partially coincident with the active-chromatin marks H3K4me3 and H3K27ac but spatially separated from HP1-enriched heterochromatin. Together, these spatial patterns support an association between the R-loop signals detected by the sensor and transcriptionally active chromatin under the conditions examined. In addition, the proximity of YOCNB and γH2AX signals after hydroxyurea treatment supports the utility of the sensor for examining the relationship between R-loop accumulation and genomic stress.

The concordant reductions detected by YOCNB and GFP-dRNH1 after hnRNPK or ZNF326 depletion further supported the use of the fluorogenic system for functional evaluation of candidate R-loop regulators. hnRNPK has been reported to bind RNA-DNA hybrids and interact with regulatory lncRNAs (62), whereas ZNF326 has been associated with transcriptional elongation (63,64). These observations raise the testable possibility that hnRNPK and ZNF326 influence R-loop homeostasis through effects on nascent RNA processing or transcription elongation. However, direct mechanistic studies will be needed to evaluate this hypothesis. In contrast, PTBP1 depletion did not alter R-loop levels despite its canonical role in splicing regulation, indicating that R-loop regulatory function is not universal among RNA-binding proteins and may depend on specific structural contexts (65). Beyond these biological considerations, a practical limitation of the probe is its lack of intrinsic nuclear selectivity and its tendency to accumulate in mitochondria, potentially complicating the interpretation of apparent R-loop dynamics. Although MitoTracker co-incubation improved nuclear contrast (Fig. S6) and quantification was confined to nuclear regions, these measures do not confer nuclear specificity on the probe. Chemical optimization of YOCNB to reduce mitochondrial partitioning may enable MitoTracker-independent imaging.

In summary, we have developed a fluorogenic live-cell imaging system that combines dRNH1-mediated targeting with conditional probe activation for precise and quantitative analysis of R-loop dynamics. By reducing concentration-dependent background and supporting reversible measurements in living cells, the sensor complements established antibody- and affinity-based approaches. Its ability to report genetic and pharmacological perturbations, resolve changes within the nucleoplasm, and localize R-loops at active genomic regions provides a practical framework for investigating R-loop homeostasis. The system’s quantitative live-cell readout supports high-content evaluation of candidate R-loop modulators and may enable future high-throughput screening after further optimization and automation. Integration with super-resolution microscopy or model organisms may further expand its utility. Collectively, this work provides a complementary framework for dynamic analysis of R-loops and for investigating their roles in genome homeostasis and disease.

## Acknowledgments

The authors thank the Analytical Instrumentation Center of Hunan University for their assistance with the High Content Analysis System. This work was supported by the National Natural Science Foundation of China (Grant Nos. 82370150, 32671938, 32300444, 32670760, 32571198 and 32370779), the Natural Science Foundation of Hunan Province (Grant No. 2024JJ3016), and the Hunan Science and Technology Innovation Plan (Grant No. 2025ZYJ003). B.S. and W.L. also acknowledge the support of startup funds provided by Hunan University.

## Author contributions

S. Z., Z. N., W. L. and B. S. designed research; S. L., J. L., X. W., S. Y., X. Z., and D. W., H. S. performed research; S. L., J. L., Y. L., T. W., F. Z., S. K., Z. N., W. L. and B. S. analyzed data; and S. L., Z. N., W. L. and B. S. wrote the paper.

The authors declare no competing interests.

## Supplementary information

### Synthesis route to the fluorogenic probe YOCNB

The synthetic scheme for YOCNB is depicted in Fig. S3, and the detailed preparation procedure is described below.

#### Synthesis of compound 1

A mixture of 4-methylquinoline (25.00 g, 175.0 mmol) and 6-bromohexanoic acid (28.50 g, 145.0 mmol) was stirred at 130 °C for 16 h. After cooling to room temperature, MTBE (500 mL) was added, and the mixture was stirred at reflux for 2 h. The mixture was filtered, and the filter cake was collected and dried by oil pump to give 29.25 g of brown solid (79% yield).

#### Synthesis of compound 2

2-methylmercaptobenzoxazole (10.00 g, 6.0 mmol) and trimethyloxonium tetrafluoroborate (11.0 g, 33.0 mmol) were mixed in dichloromethane (DCM, 500 mL) under nitrogen atmosphere at room temperature for 5 h. The mixture was then added to diethyl ether (1 L), and the resulting precipitate was collected by filtration to afford 7.90 g of white solid (49% yield).

#### Synthesis of compound 3

To a mixture of compound 1 (7.10 g, 27.5 mmol) and 2 (7.90 g, 27.5 mmol) in DCM (300 mL), was added TEA (4.17 g, 40.0 mmol) with stirring. The mixture was stirred at room temperature for 3 h, then concentrated in vacuo. The residue was dissolved in MeCN and concentrated in vacuo again. The residue was washed with THF to give 2.11 g of yellow solid (20% yield).

#### Synthesis of compound 4

N,N-Diisopropylethylamine (7.64 g, 58.8 mmol) and bromomethyl methyl ether (7.35 g, 58.8 mmol) were added to a solution of 3-methyl-4-bromophenol (10.00 g, 53.5 mmol) in 200 mL of dry DCM under nitrogen atmosphere at 0 °C. The resulting mixture was stirred for 30 min at 0 °C, then overnight at room temperature. The organic mixture was diluted with aqueous 10% NaOH (100 mL) and extracted with DCM (3 x 30 mL). The organic layers were combined, dried over MgSO_4_, filtered, and concentrated in vacuo. The crude product was purified by chromatography (PE:EA=4:1) to give 10.42 g of pale brown oil (84% yield).

#### Synthesis of compound 5

To a solution of compound 4 (10.42 g, 45.1 mmol) and NBS (9.64 g, 54.1 mmol) in CCl_4_ (500 mL), was added AIBN (3.70 g, 12.5 mmol). The mixture was stirred at reflux for 5 h, then cooled to room temperature, filtered, and concentrated. The residue was purified by chromatography (PE:EA=20:1) to give 7.62 g of colorless oil (55% yield).

#### Synthesis of compound 6

4-mercaptophenylacetic acid (10.00 g, 59.5 mmol) was added to a solution of chlorotriphenylmethane (15.00 g, 54.0 mmol) in anhydrous DCM (250 mL) under nitrogen. After stirring for 5 h under nitrogen, the reaction was quenched with 1 N NaOH (100 mL). The suspension was extracted with ethyl acetate (100 mL), and the organic phase was washed with brine (250 mL), dried over anhydrous MgSO_4_. The residue was purified by chromatography (PE:EA=3:1) to afford 20.11 g of yellow solid (83% yield).

#### Synthesis of compound 7

To a mixture of compound 6 (20.00 g, 48.8 mmol), 4-nitrobenzylamine hydrochloride (9.20 g, 48.8 mmol), EDCI (11.30 g, 58.5 mmol) and HOBt (7.90 g, 58.5 mmol) in anhydrous DMF (250 mL) was added DIPEA (9.51 g, 73.1 mmol). The mixture was stirred at room temperature for 16 h, then was poured into water (1000 mL) and extracted by ethyl acetate (3×500 mL). The organic layer was washed with brine (500 mL), dried over Na_2_SO_4_, and concentrated in vacuo. The residue was purified by chromatography (DCM) to give 18.52 g of pale yellow solid (70% yield).

#### Synthesis of compound 8

A mixture of compound 7 (18.52 g, 34.1 mmol), triisopropylsilane (50 mL) and TFA (50 mL) in anhydrous DCM (250 mL) was stirred at room temperature for 1 h, then the mixture was concentrated in vacuo. The residue was dissolved in DCM (500 mL), washed by 10% citric acid aqueous solution (300 mL) and then by brine (300 mL). The organic layer was concentrated in vacuo and the residue was triturated in DCM (100 mL). The yellow solid was collected by filtration and dried by oil pump to give 6.50 g (63% yield).

#### Synthesis of compound 9

Sodium hydride (60% in oil, 2.37 g, 59.3 mmol) was dissolved in DMF (100 mL) and stirred at 0°C for 2 h. A solution of 1-bromo-2-(bromomethyl)-4-(methoxymethoxy)benzene (5.00 g, 16.2 mmol) and compound 2 (5.00 g, 14.8 mmol) in DMF (50 mL) was then added at 0°C. After 2 h, the solvent was removed, and the residue was partitioned between ethyl acetate (250 mL) and water (300 mL). The organic layer was dried over Na_2_SO_4_ and concentrated. The residue was purified by chromatography (PE:EA=1:1) to give 3.27 g of palely yellow solid (39% yield).

#### Synthesis of compound 10

Compound 9 (3.27 g, 5.8 mmol), triphenylphosphine (0.45 g, 1.7 mmol), methyl acrylate (2.50 g, 28.9 mmol), palladium(II) acetate (193.0 mg, 0.85 mmol), potassium fluoride (1.00 g, 17.3 mmol), and TEA (2.93 g, 28.9 mmol) were dissolved in DMF (100 mL) and microwaved for 1.5 h (170°C, 170 W). After solvent removal, the residue was partitioned between water (50 mL) and ethyl acetate (50 mL). The organic layer was dried over Na_2_SO_4_ and the remaining solvent was evaporated. The residue was purified by chromatography (PE:EA=3:7) to give 1.80 g of colorless oil (55% yield).

#### Synthesis of compound 11

Compound 10 (1.80 g, 3.15 mmol) was dissolved in THF (25 mL), and 2N aqueous NaOH was added dropwise to bring the solution to pH 12 at room temperature. After stirring for 48 h, the mixture was concentrated in vacuo. The residue was dissolved in water (100 mL) and washed by MTBE (3×50 mL).

The aqueous layer was acidified to pH 5 with 10% aqueous citric acid, extracted with MTBE (5×50 mL). The MTBE layer was then washed with brine (50 mL) and dried over Na_2_SO_4_, and concentrated in vacuo to give 1.38 g of colorless oil (79% yield).

#### Synthesis of compound 12

Compound 11 (0.70 g, 1.20 mmol), HBTU (1.02 g, 2.75 mmol), DMAP (310 mg, 2.50 mmol) were dissolved in DMF (50 mL) and stirred at room temperature for 90 min. Compound 8 (0.91 g, 3.00 mmol) was then added, and the mixture was stirred at room temperature for another 16 h. After solvent removal, the residue was dissolved in ethyl acetate (200 mL) and washed with 10% aqueous citric acid (100 mL). The organic layer was dried over Na_2_SO_4_, and evaporated. The residue was purified by chromatography (EA) to give 0.39 g of colorless oil (38% yield).

#### Synthesis of compound 13

A mixture of compound 12 (0.39 g, 0.46 mmol) in DCM (10 mL) and TFA (5 mL) was stirred at room temperature for 90 min, then concentrated in vacuo. The residue was dried by oil pump for 16 h to give 0.35 g of pale brown solid (90% yield).

#### Synthesis of YOCNB

A mixture of compound 13 (0.35 g, 0.5 mmol), compound 3 (0.39 g, 1.0 mmol), PyBOP (700 mg, 1.4 mmol), HOBt (217 mg, 1.5 mmol), and TEA (212 mg, 2.1 mmol) in DMF (6 mL) was stirred at room temperature for 16 h. The solvent was removed, and the residue was purified using reversed-phase HPLC for three times, eluted with H_2_O/acetonitrile containing 0.1% TFA to give 5.2 mg of yellow solid (1% yield).

^1^H NMR (400 MHz, ACETN-d_6_): δ 1.45(m, 2H), 1.67(m, 2H), 1.99(m, 2H), 2.19(m, 2H), 3.17(m, 2H), 3.44-3.68(m, 20H), 3.95(s, 3H), 4.54(d, *J* = 6.4 Hz, 2H), 4.59(s, 2H), 4.65(t, *J* = 7.4 Hz, 2H), 6.34(s, 1H), 6.67(d, *J* = 15.6 Hz, 1H), 6.83(dd, *J* = 2.4 Hz, *J* = 8.8 Hz, 1H), 6.95(d, *J* = 2.4 Hz, 1H), 7.40-7.46(m, 5H), 7.52(d, *J* = 9.2 Hz, 2H), 7.60(m, S7 1H), 7.64(d, *J* = 8.8 Hz, 1H), 7.73(m, 2H), 7.91(d, *J* = 15.6 Hz, 1H), 8.00(m, 1H), 8.11-8.20(m, 4H), 8.46(d, *J* = 6.8 Hz, 1H), 8.71(d, *J* = 9.2 Hz, 1H);

---

**Supplementary Fig. 1.**
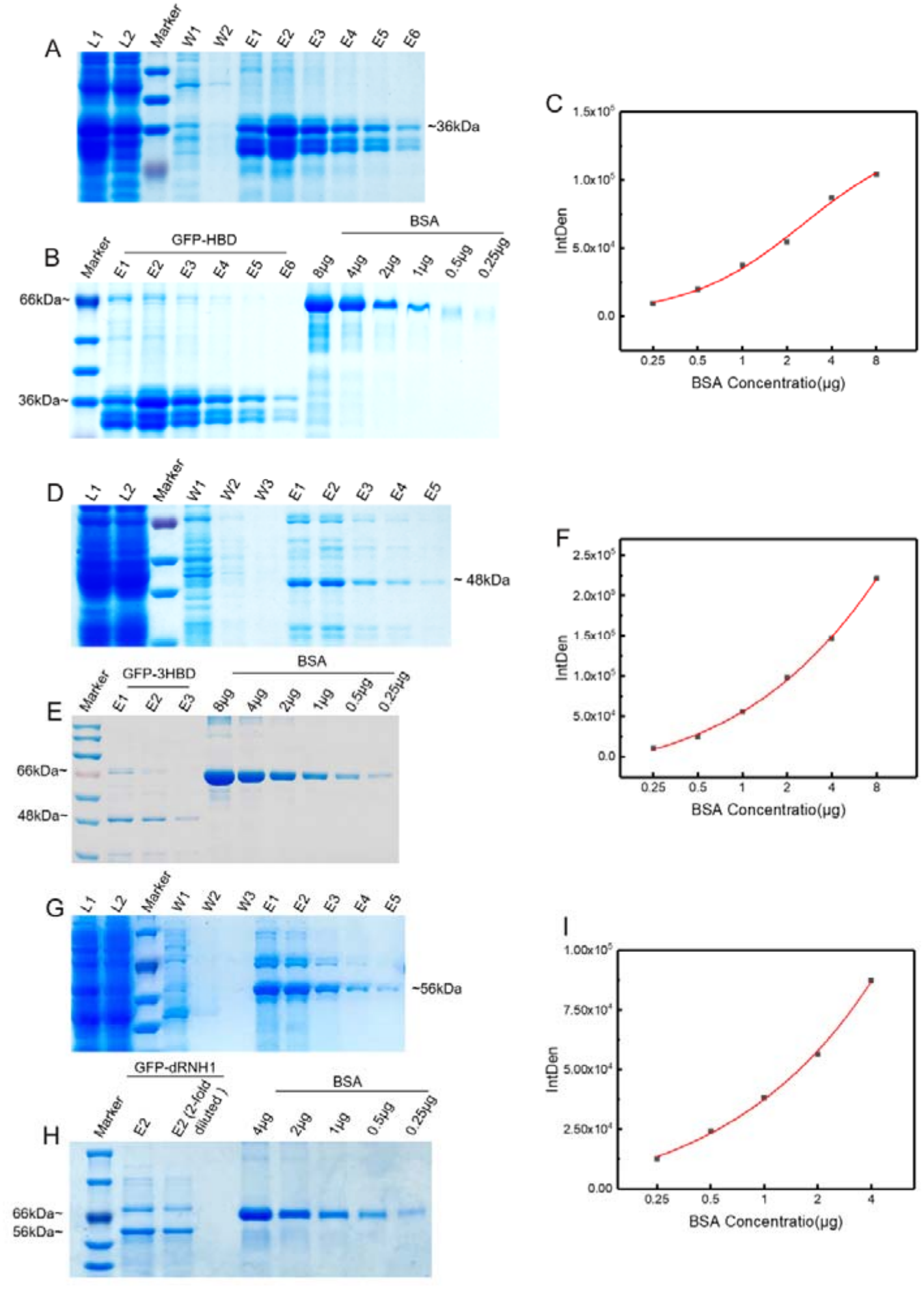
Expression, purification and quantification of GFP-dRNH1, GFP-HBD, and GFP-3HBD fusion proteins. Each protein was purified using Ni-NTA Superflow resin, and the purified fractions were resolved on 10% Tris-glycine SDS-PAGE gels stained with Coomassie Brilliant Blue G-250. (A) GFP-HBD purification fractions: L1, supernatant; L2, column flow-through; W1-W3, wash fractions; E1-E6, elution fractions. GFP-HBD is indicated at 36 kDa. (B and C) Protein concentration quantified using a BSA standard curve. (B) Samples: GFP-HBD (E1-E6) alongside BSA standards (8, 4, 2, 1, 0.5 and 0.25 μg). (C) Standard curve (R^2^=0.996) generated by plotting Integrated Density (IntDen) against BSA concentration. The calculated protein concentrations were: E1, 2.80 μg/μL; E2, 7.27 μg/μL; E3, 3.30 μg/μL; E4, 1.60 μg/μL; E5, 1.03 μg/μL; E6, 0.36 μg/μL. (D) GFP-3HBD purification fractions: L1, supernatant; L2, column flow-through; W1-W3, wash fractions; E1-E5, elution fractions. GFP-3HBD is indicated at 48 kDa. (E and F) Protein concentration quantified using a BSA standard curve. (E) Samples: GFP-3HBD (E1-E3) alongside BSA standards (8, 4, 2, 1, 0.5 and 0.25 μg). (F) Standard curve (R^2^=0.999) generated by plotting Integrated Density (IntDen) against BSA concentration. The calculated protein concentrations were: E1, 0.55 μg/μL; E2, 0.40 μg/μL; E3 exceeded the linear range. (G) GFP-dRNH1 purification fractions: L1, supernatant; L2, column flow-through; W1-W3, wash fractions; E1-E5, elution fractions. GFP-dRNH1 is indicated at 56 kDa. (H and I) Quantification of GFP-dRNH1 (undiluted and 2-fold diluted) alongside BSA standards (R^2^=0.999). The concentration of GFP-dRNH1 was determined to be approximately 1.45 μg/μL.

**Supplementary Fig. 2.**
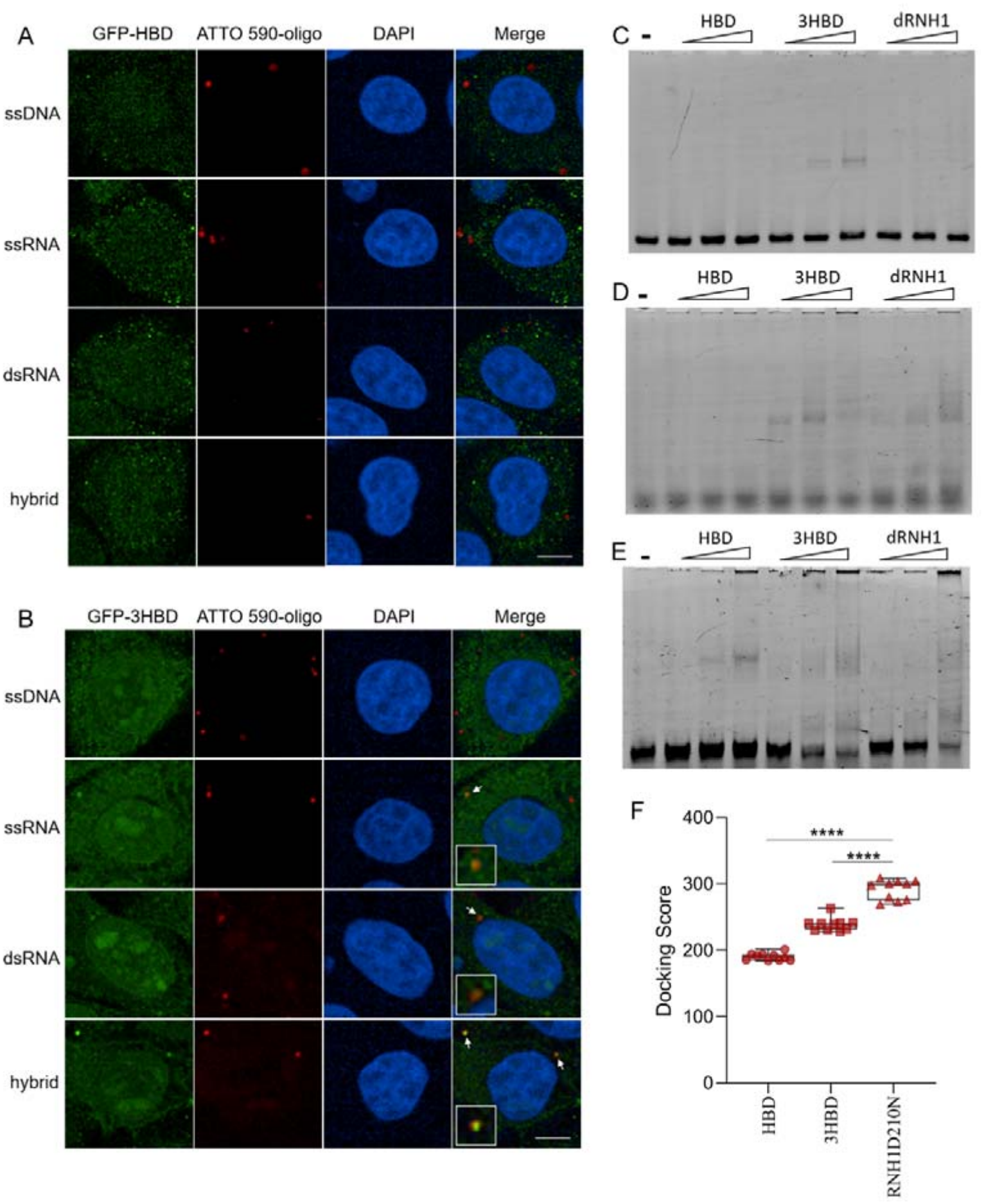
Binding specificity of GFP-dRNH1, GFP-HBD, and GFP-3HBD for RNA-DNA hybrids and other nucleic acids. (A) Imaging of HeLa cells transfected with ATTO 590-labeled RNA-DNA hybrids, dsRNA, ssDNA, or ssRNA, and probed with GFP-HBD. Scale bar, 5 μm. (B) Imaging of HeLa cells transfected with ATTO 590-labeled RNA-DNA hybrids, dsRNA, ssDNA, or ssRNA, and stained with GFP-3HBD. Scale bar, 5 μm. (C-E) Electrophoretic mobility shift assays (EMSA) examining binding of GFP-HBD, GFP-3HBD, and GFP-dRNH1 to various nucleic acid substrates. ATTO 590-labeled ssDNA (C), ssRNA (D), or dsRNA (E) were incubated with increasing concentrations of GFP-HBD, GFP-3HBD and GFP-dRNH1, and the resulting complexes were resolved by a native polyacrylamide gel electrophoresis. (F) Docking scores for RNA-DNA hybrid binding to HBD, 3HBD, and dRNH1, calculated using HDOCK software.

**Supplementary Fig. 3.**
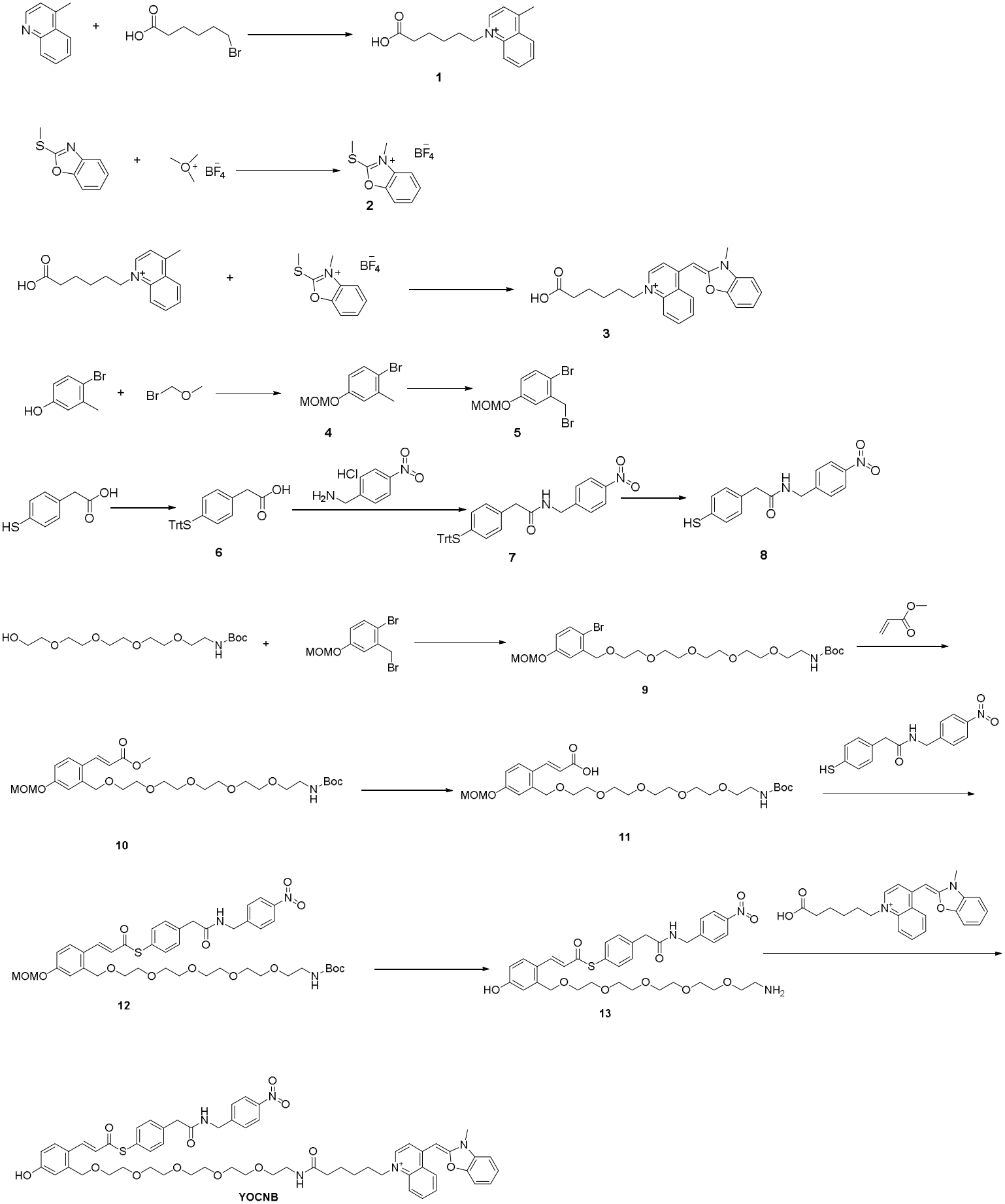
Synthesis of YOCNB.

**Supplementary Fig. 4.**
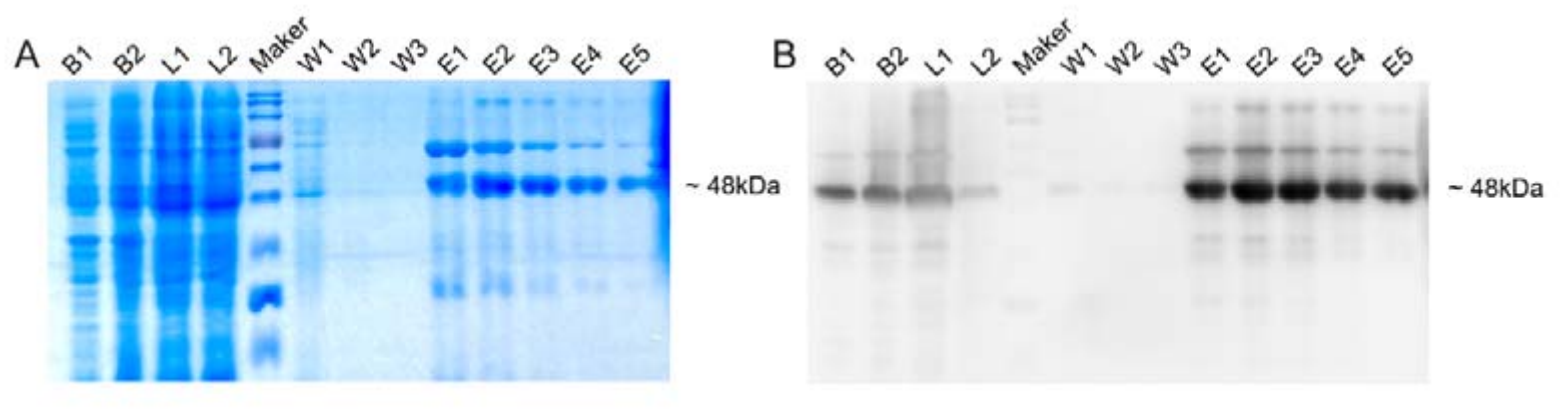
Expression and purification of PYP3R-dRNH1 fusion protein. (A) Coomassie Brilliant Blue staining and (B) anti-His tag Western blot analysis of fractions from the Ni-NTA purification of PYP3R-dRNH1 (∼48 kDa) following SDS-PAGE on a 10% Tris-glycine gel. Lanes are labeled as follows: B1, uninduced bacterial lysate; B2, induced bacterial lysate; L1, lysate supernatant; L2, column flow-through; W1-W3, wash fractions; E1-E5, elution fractions.

**Supplementary Fig. 5.**
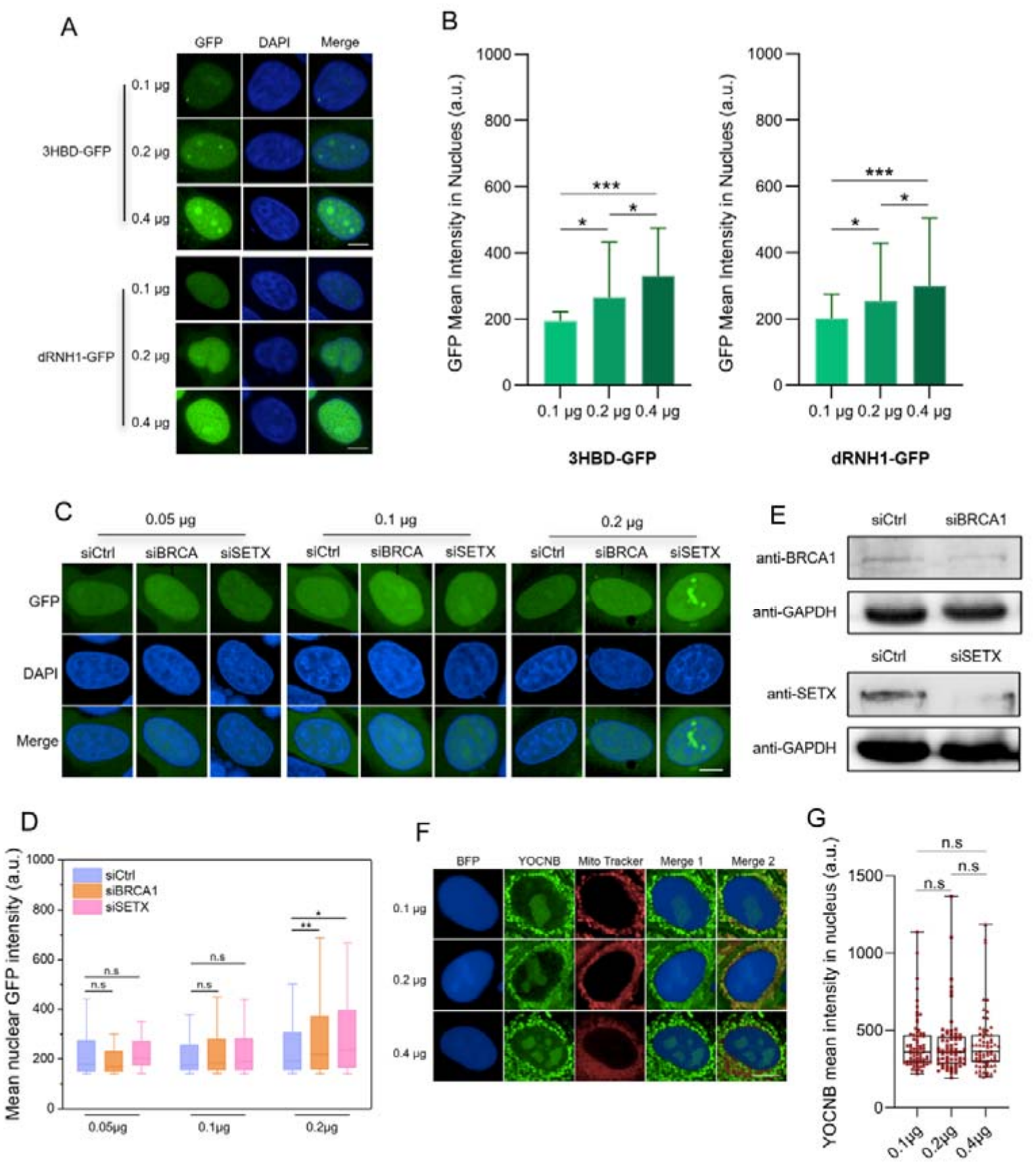
Validation of transfection-based R-loop imaging systems. (A) Fluorescence images of HeLa cells transfected with low, medium, or high concentrations of plasmid encoding 3HBD-GFP or dRNH1-GFP. (B) Quantification of mean nuclear GFP intensity for 3HBD-GFP (left, n=22, 53, 55) and dRNH1-GFP (right, n=58, 137, 178) at indicated plasmid concentrations. (C) Fluorescence images of HeLa cells depleted of BRCA1 or SETX by siRNA and transfected with the indicated amounts (0.05, 0.1, or 0.2 μg) of plasmid encoding dRNH1-GFP. (D) Quantification of nuclear GFP intensity of dRNH1-GFP under siCtrl, siBRCA1, or siSETX conditions at the indicated plasmid concentrations. Sample sizes in (D) were n=50, 31, and 30 (0.05 μg); n=59, 43, and 55 (0.1 μg); and n=109, 96, and 112 (0.2 μg) for siCtrl, siBRCA1, and siSETX, respectively. (E) Western blot analysis confirming BRCA1 (up) and SETX (down) knockdown efficiency in HeLa cells, with GAPDH as internal loading control. (F) Representative fluorescence images of HeLa cells transfected with the indicated amounts (0.1, 0.2, or 0.4 μg) of PYP3R-dRNH1-BFP and stained with YOCNB and MitoTracker. (G) Quantification of mean nuclear YOCNB fluorescence intensity at the indicated PYP3R-dRNH1-BFP plasmid concentrations (n=71, 67, and 69 for 0.1, 0.2, and 0.4 μg, respectively). P-values in (B), (D) and (G) were calculated using two-sided Mann–Whitney U tests and are shown in each panel.

**Supplementary Fig. 6.**
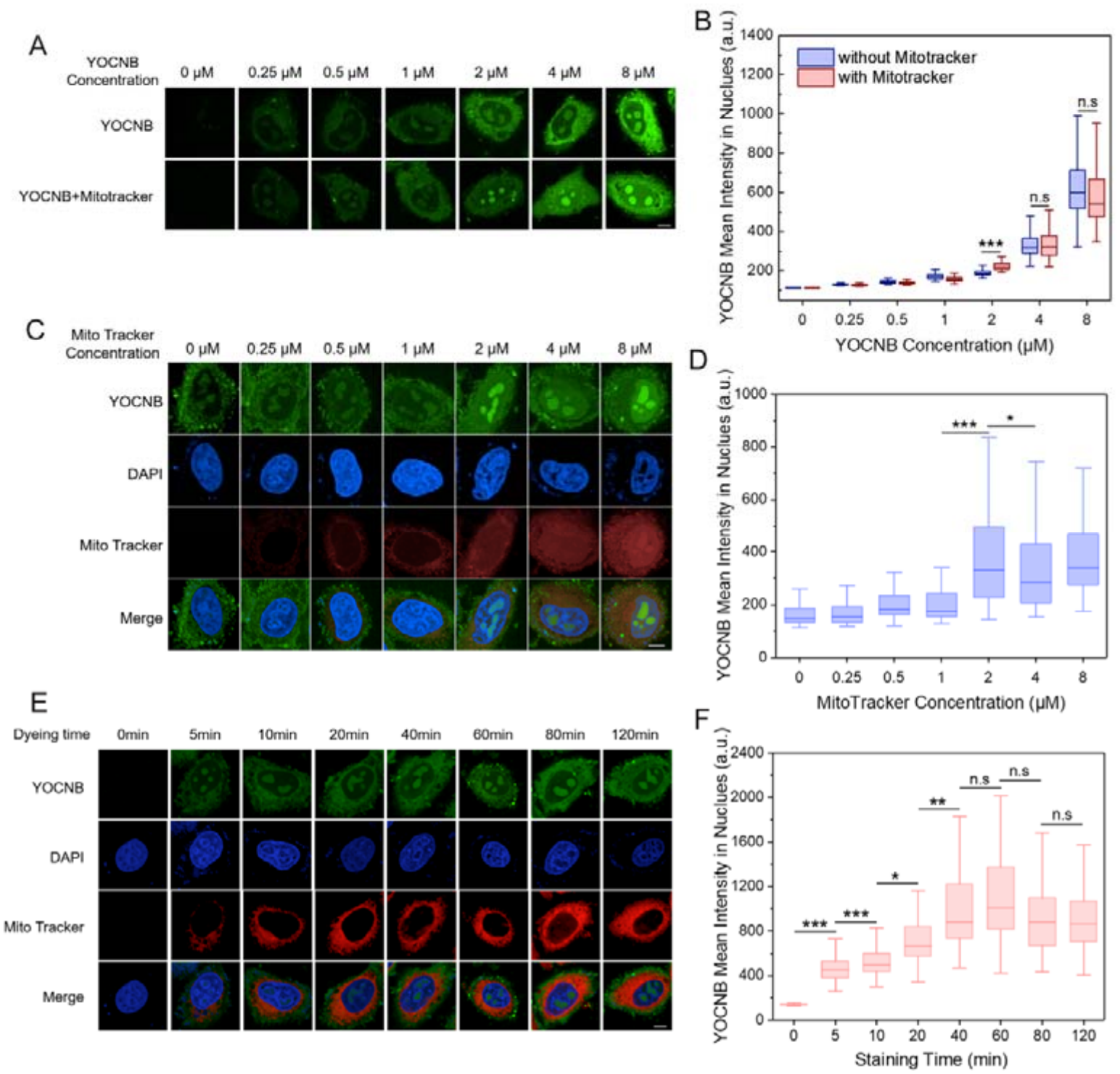
Optimization of YOCNB and MitoTracker conditions for bimodal imaging. (A) Fluorescence images of HeLa cells treated with varying concentrations of YOCNB. Scale bar, 5μm. (B) Quantification of mean nuclear YOCNB intensity. From left to right, n=76, 82, 60, 86, 82, 64, 85, 87, 56, 60, 66, 74, 93, 66. (C) Fluorescence images of HeLa cells treated with varying concentrations of MitoTracker. Scale bar, 5 μm. (D) Quantification of mean nuclear YOCNB intensity. From left to right, n=103, 99, 93, 97, 112, 81, 69. (E) Fluorescence images of HeLa cells treated with varying MitoTracker staining durations. Scale bar, 5 μm. (F) Quantification of mean nuclear YOCNB intensity. From left to right, n=132, 129, 101, 113, 139, 121, 140, 123. P-values in (B), (D) and (F) were calculated using two-sided Mann–Whitney U tests and are shown in each panel.

**Supplementary Fig. 7.**
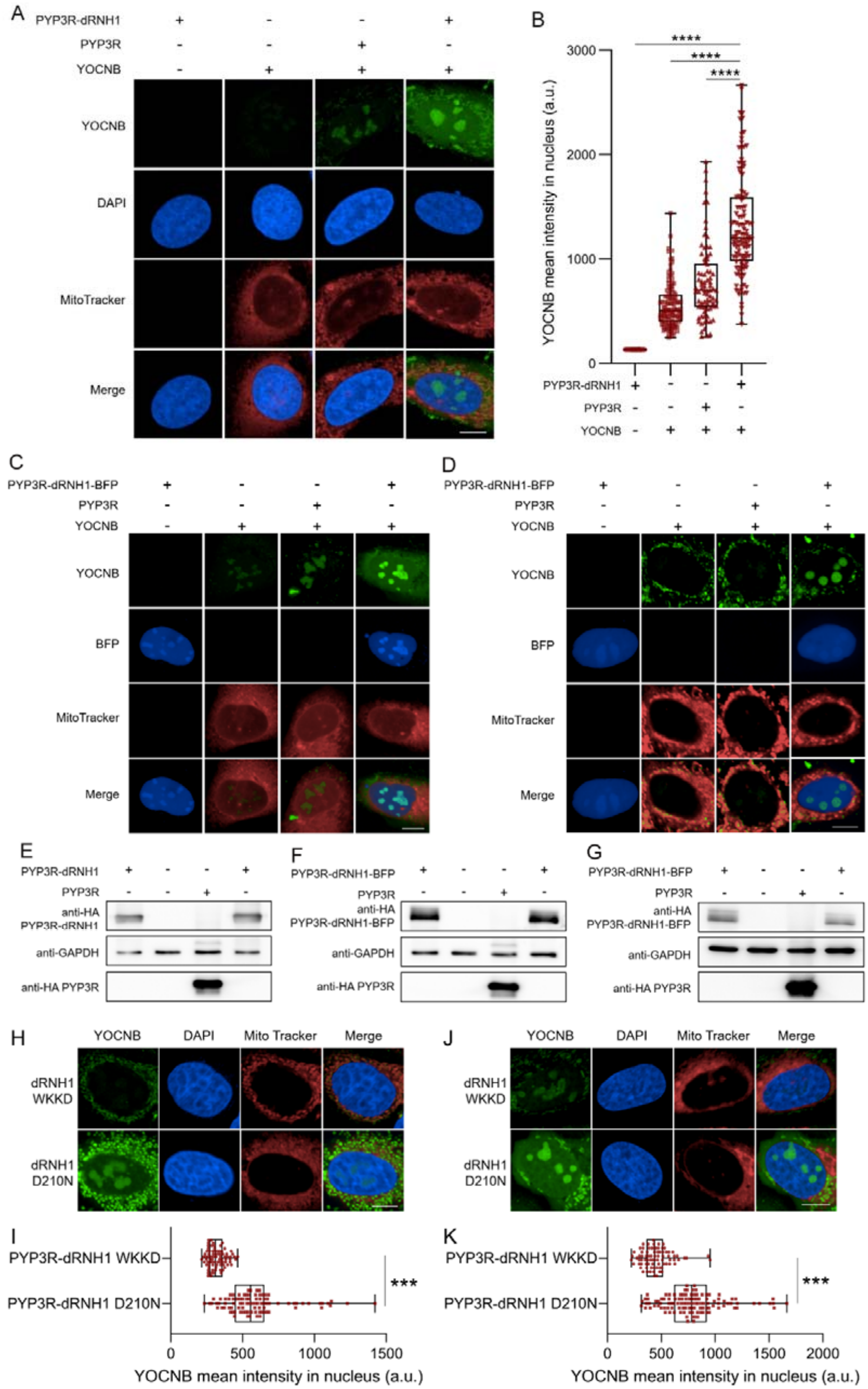
Validation of the sensor for live-cell R-loop imaging across cell lines. (A) Live-cell imaging of R-Loops in U2OS cells transfected with empty vector or plasmids encoding PYP3R-dRNH1 or PYP3R. Scale bar, 5 μm. (B) Quantification of mean YOCNB intensity in the nucleus. From left to right, n=117, 114, 80, 118. P-values were calculated using two-sided Mann-Whitney U-test. (C, D) Live-cell imaging of R-loops in U2OS (C) and HeLa (D) cells transfected with empty vector or plasmids encoding PYP3R-dRNH1-BFP or PYP3R. Scale bars, 5 µm. (E–G) Western blot analysis of U2OS (E, F) or HeLa (G) cells transfected with empty plasmid or plasmids encoding PYP3R-dRNH1, PYP3R-dRNH1-BFP, or PYP3R as indicated. (H) Representative live-cell fluorescence images of HeLa cells expressing PYP3R-dRNH1 WKKD or **the** PYP3R-dRNH1 D210N **mutant** and stained with YOCNB and MitoTracker. Scale bar, 5 **µm**. (I) Quantification of mean nuclear YOCNB intensity in HeLa cells expressing PYP3R-dRNH1 WKKD or PYP3R-dRNH1 D210N (from top to bottom, n=82 and 91, respectively). (J) Representative live-cell fluorescence images of U2OS cells expressing PYP3R-dRNH1 WKKD or PYP3R-dRNH1 D210N and stained with YOCNB and MitoTracker. Scale bar, 5 μm. (K) Quantification of mean nuclear YOCNB intensity in U2OS cells expressing PYP3R-dRNH1 WKKD or PYP3R-dRNH1 D210N (from top to bottom, n=81 and 113, respectively). P-values in (I) and (K) were calculated using two-sided Mann–Whitney U tests.

**Supplementary Fig. 8.**
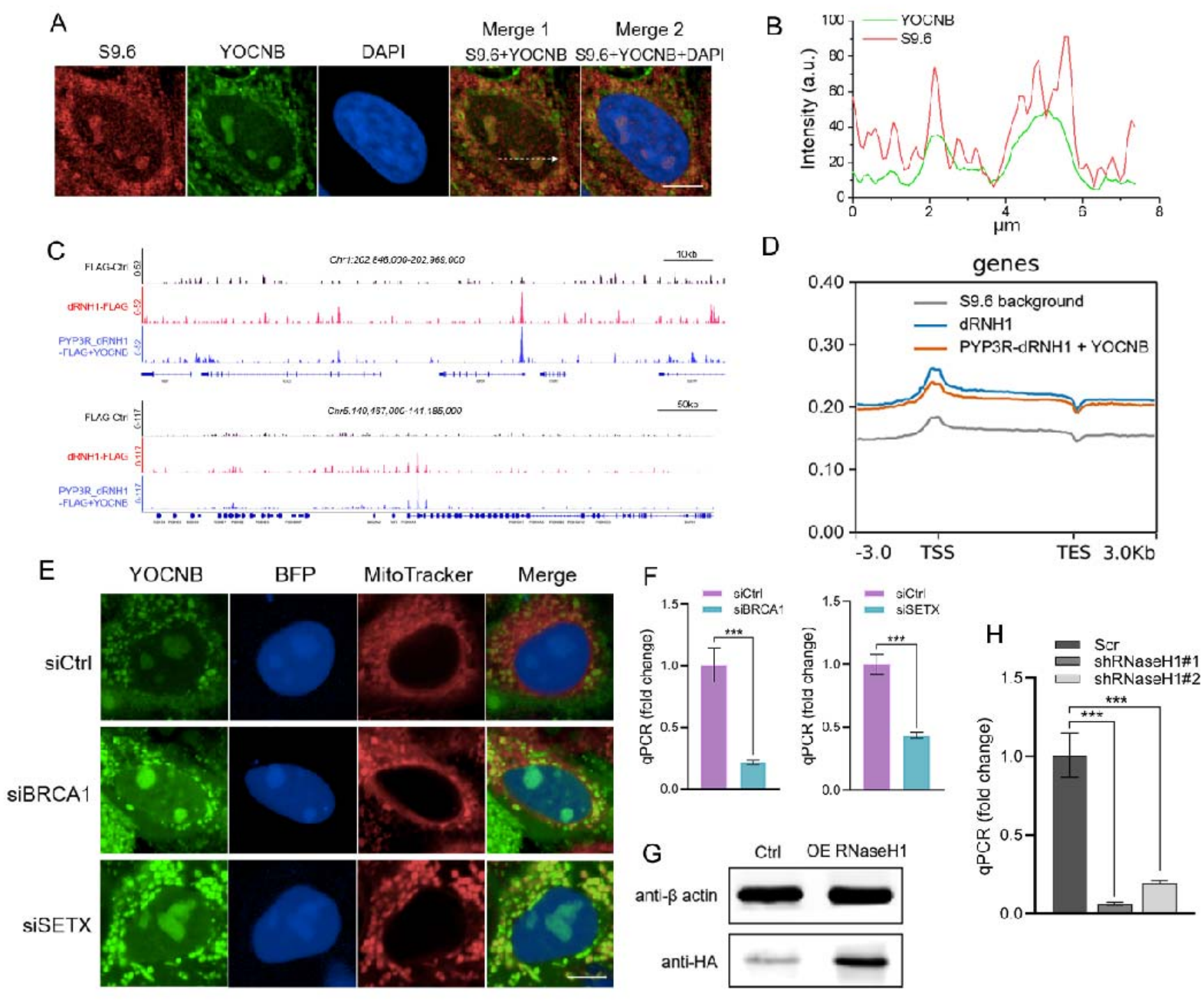
Validation of sensor specificity and functionality. (A) Colocalization analysis of R-loop probes in methanol-fixed HeLa cells. Cells were transfected with PYP3R-dRNH1 and labeled with YOCNB and S9.6 antibody. Merged images (S9.6, red; YOCNB, green; DAPI, blue). Scale bar, 5 μm. (B) Line-scan demonstrating colocalization between S9.6 and YOCNB signals. (C) Representative genome browser tracks showing CUT&Tag signals for FLAG control, FLAG-dRNH1, and FLAG-PYP3R-dRNH1 + YOCNB at selected genomic regions. (D) Metagene profiles of S9.6 CUT&Tag signals in background-control cells and in cells expressing dRNH1 or the PYP3R-dRNH1 + YOCNB across gene bodies, from 3 kb upstream of the transcription start site (TSS) to 3 kb downstream of the transcription end site (TES). (E) Live-cell imaging of R-loops in control, BRCA1-depleted, or SETX-depleted HeLa cells expressing PYP3R-dRNH1-BFP. Scale bar, 5 μm. (F) RT-qPCR analysis of BRCA1 (left) and SETX (right) knockdown efficiency in HeLa cells used for live-cell imaging. mRNA levels were normalized to GAPDH. (G) Western blot analysis of HeLa cells overexpressing wild-type RNase H1 or control vector. (H) RT-qPCR analysis of RNase H1 knockdown efficiency using two independent shRNAs and a scrambled control.

**Supplementary Fig. 9.**
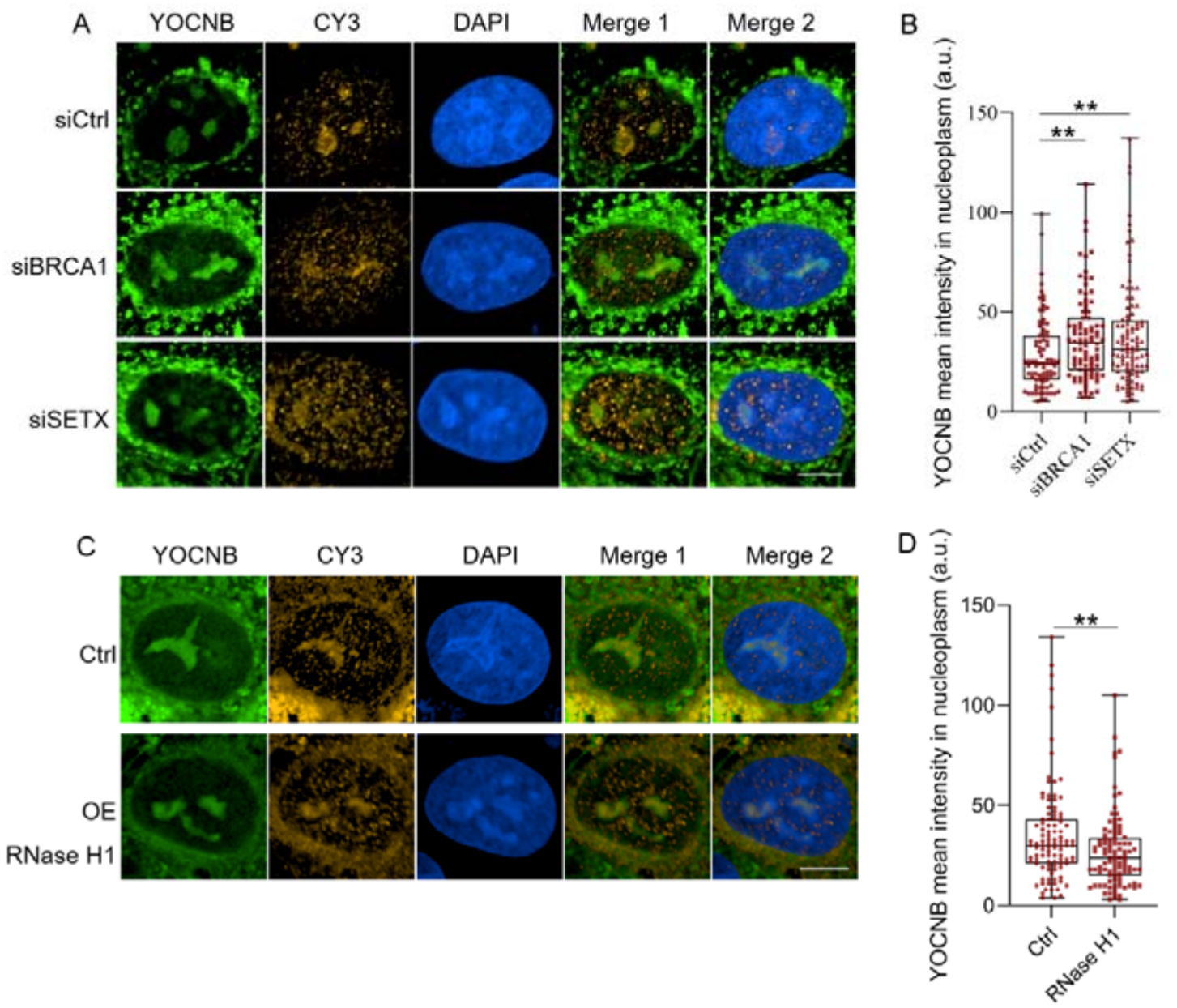
Validation of nucleoplasmic R-loop detection by the live-cell sensor. (A) Fluorescence images showing YOCNB signals in siCtrl, siBRCA1, and siSETX HeLa cells. Cy3 staining was used to delineate nucleolar regions, which were excluded from nucleoplasmic YOCNB signal analysis. Scale bar, 5 μm. (B) Quantification of mean nucleoplasmic YOCNB fluorescence intensity under the indicated conditions. From left to right, n=84, 90, 97. (C) Fluorescence images showing YOCNB signals in control and RNase H1-overexpressing HeLa cells. Scale bar, 5 μm. (D) Quantification of mean nucleoplasmic YOCNB fluorescence intensity under the indicated conditions. From left to right, n=103, 100. P-values in (B) and (D) were calculated using two-sided Mann–Whitney U tests.

**Supplementary Fig. 10.**
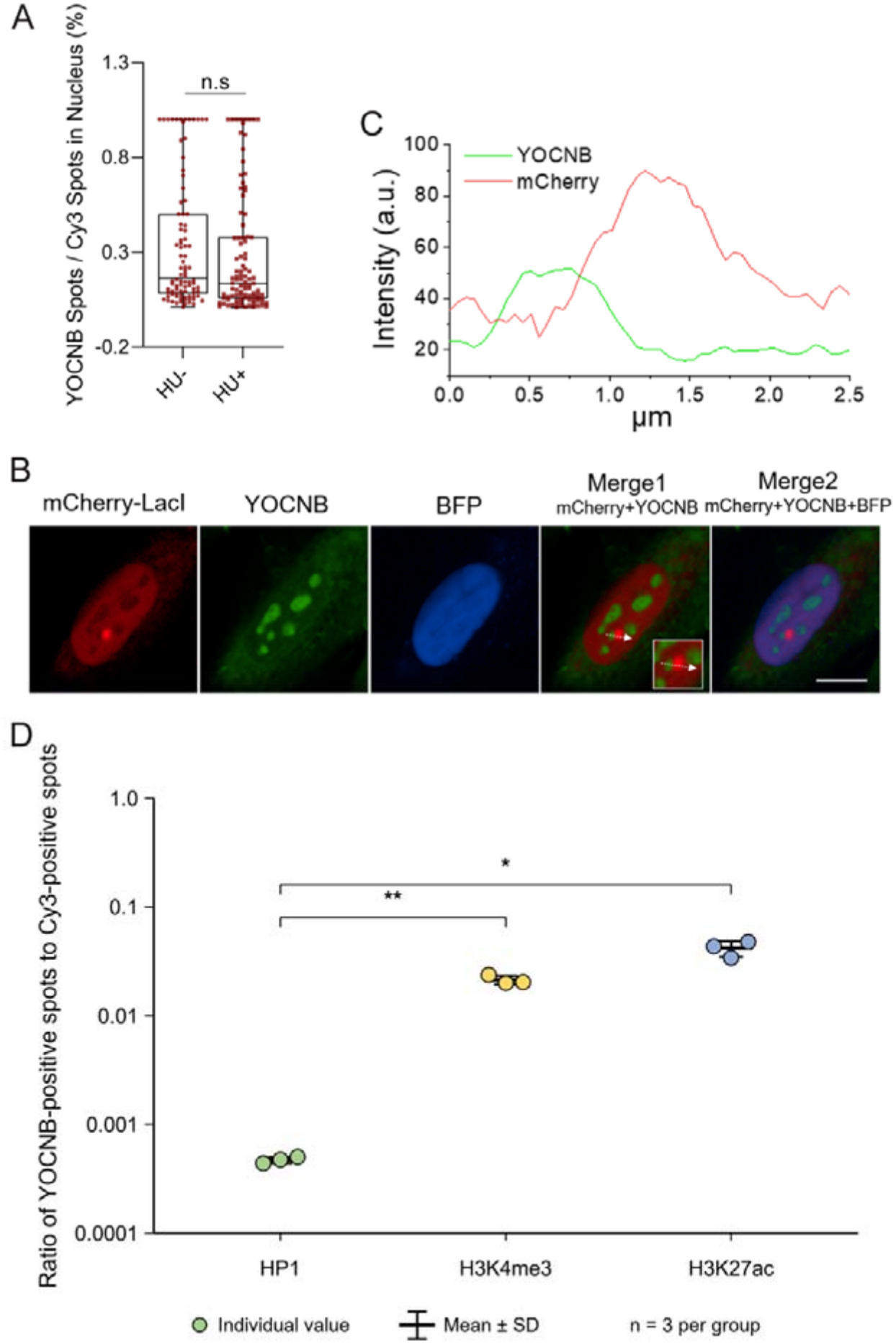
Quantitative and spatial analysis of YOCNB signals relative to DNA damage, a defined transcriptional locus, and chromatin markers. (A) Percentage ratio of the number of nuclear YOCNB-positive spots to Cy3-labeled γH2AX-positive spots in untreated (HU−) and hydroxyurea-treated (HU+) HeLa cells (HU−, n=90; HU+, n=98). (B) Images of U2OS cells expressing mCherry-LacI and PYP3R-dRNH1-BFP, followed by staining with YOCNB. Scale bar, 5 μm. (C) Line-scan analysis showing close proximity between mCherry-LacI and YOCNB signals. (D) Ratio of YOCNB-positive spots detected in the GFP channel to Cy3-positive immunofluorescent spots for HP1, H3K4me3, and H3K27ac. The y-axis is shown on a logarithmic scale. Individual values and the mean ± SD are shown; N = 3 independent measurements per group.

**Supplementary Fig. 11.**
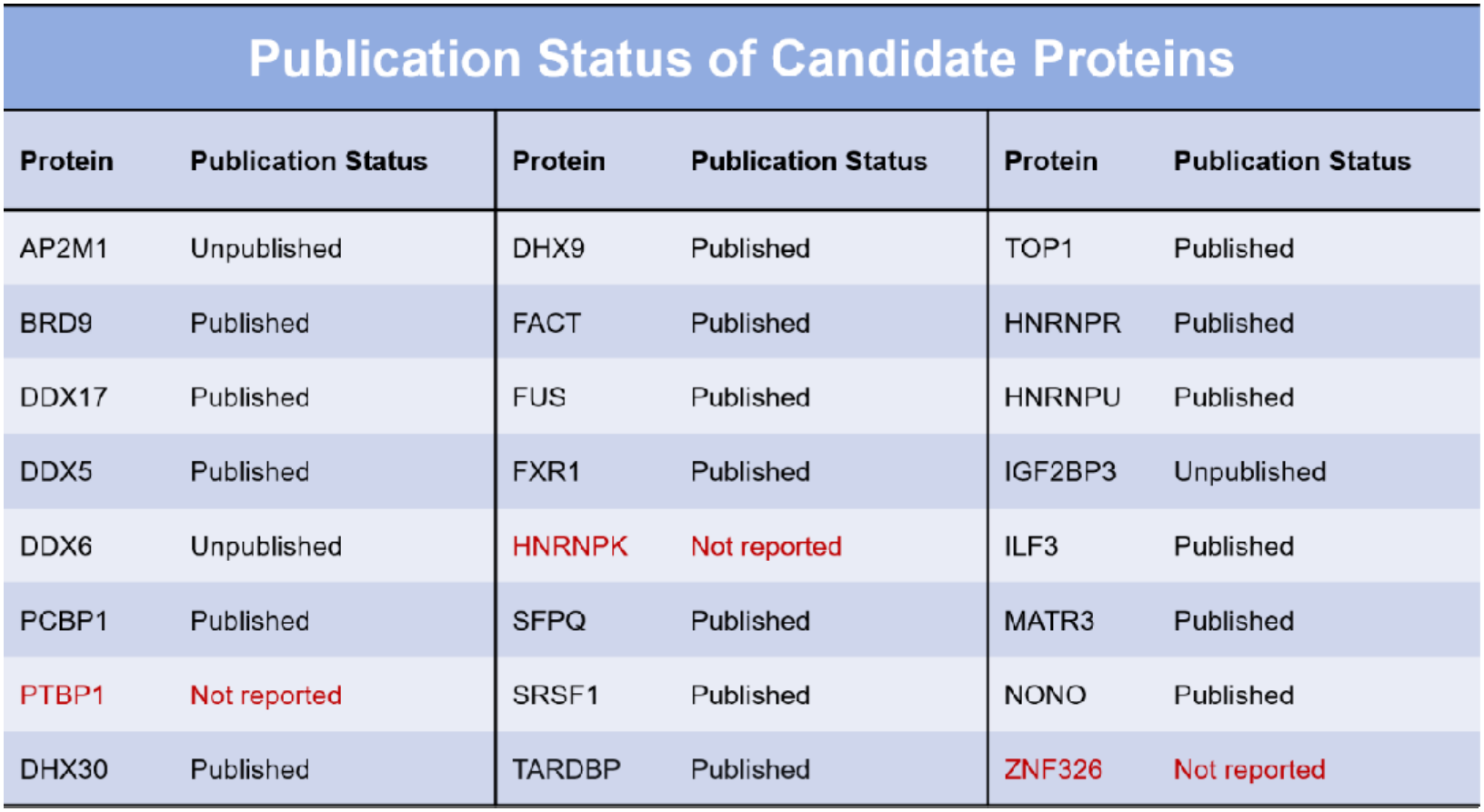
Literature-based overview of candidate R-loop regulators. The table shows the publication-status categories assigned to 24 candidate proteins during an assessment of the R-loop literature. PTBP1, hnRNPK, and ZNF326 are highlighted in red because they were selected for depletion-based live-cell imaging (Fig. 8).

**Supplementary Table 1.**
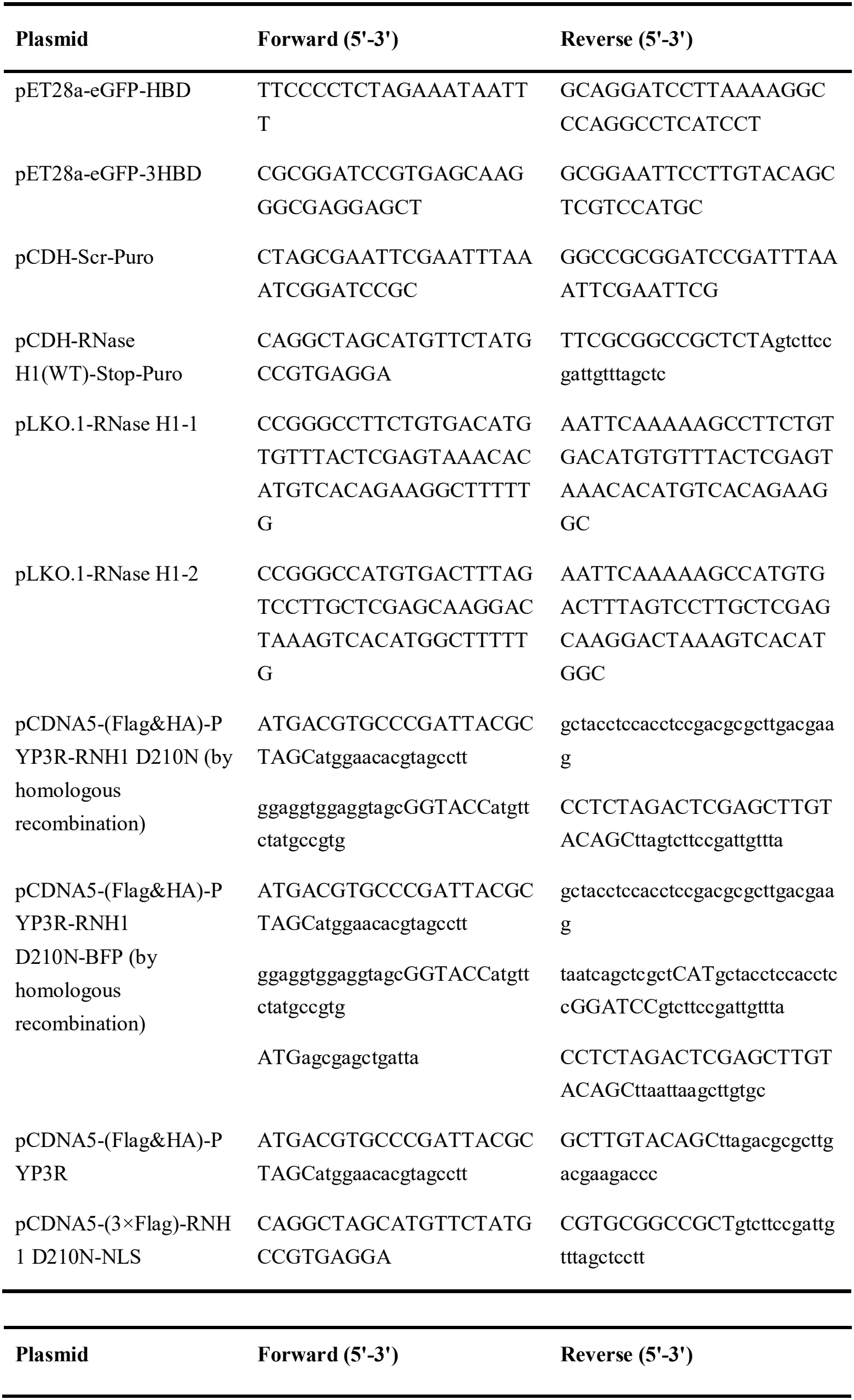
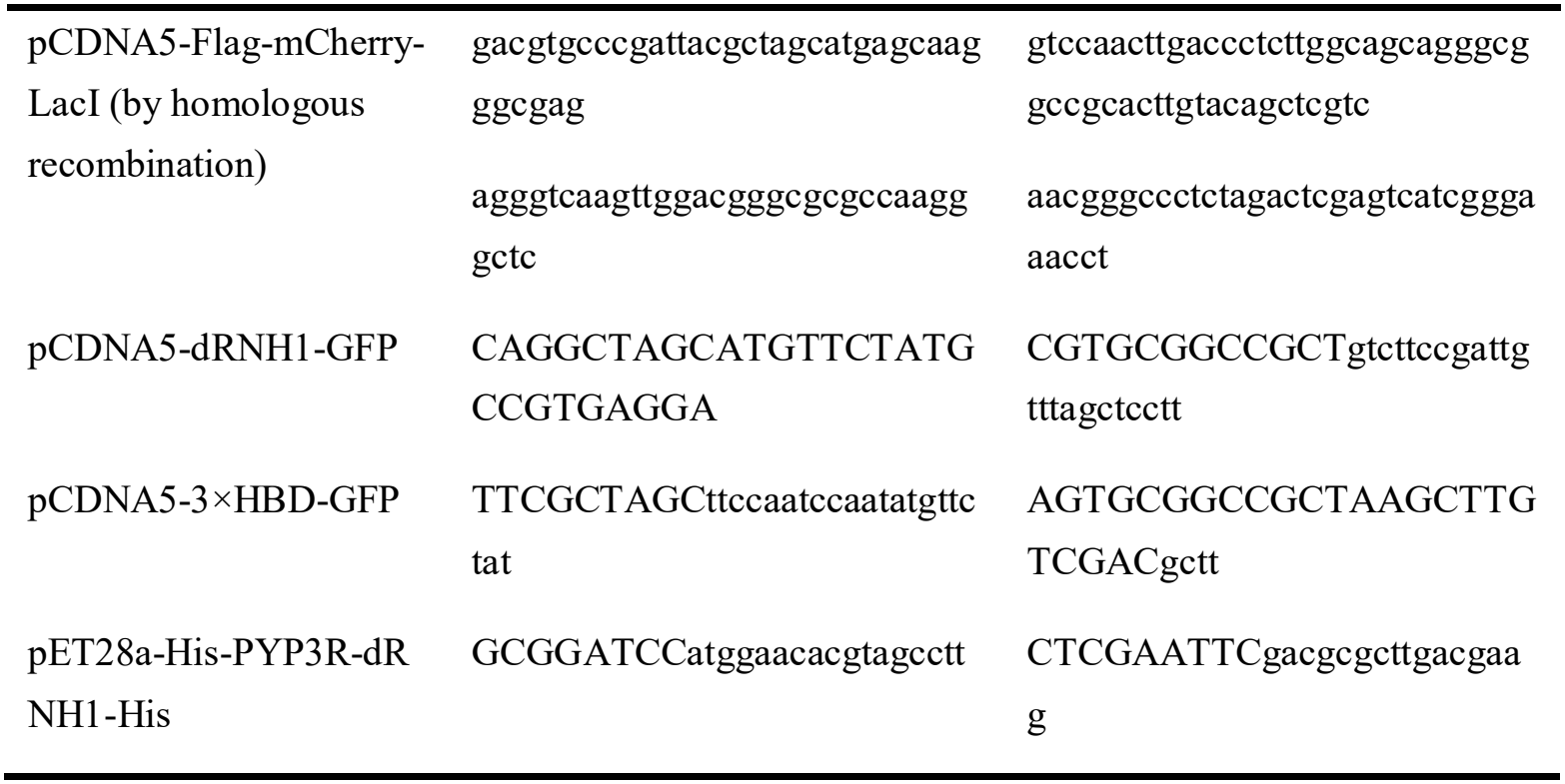
Primers used for plasmid construction.

**Supplementary Table 2.**
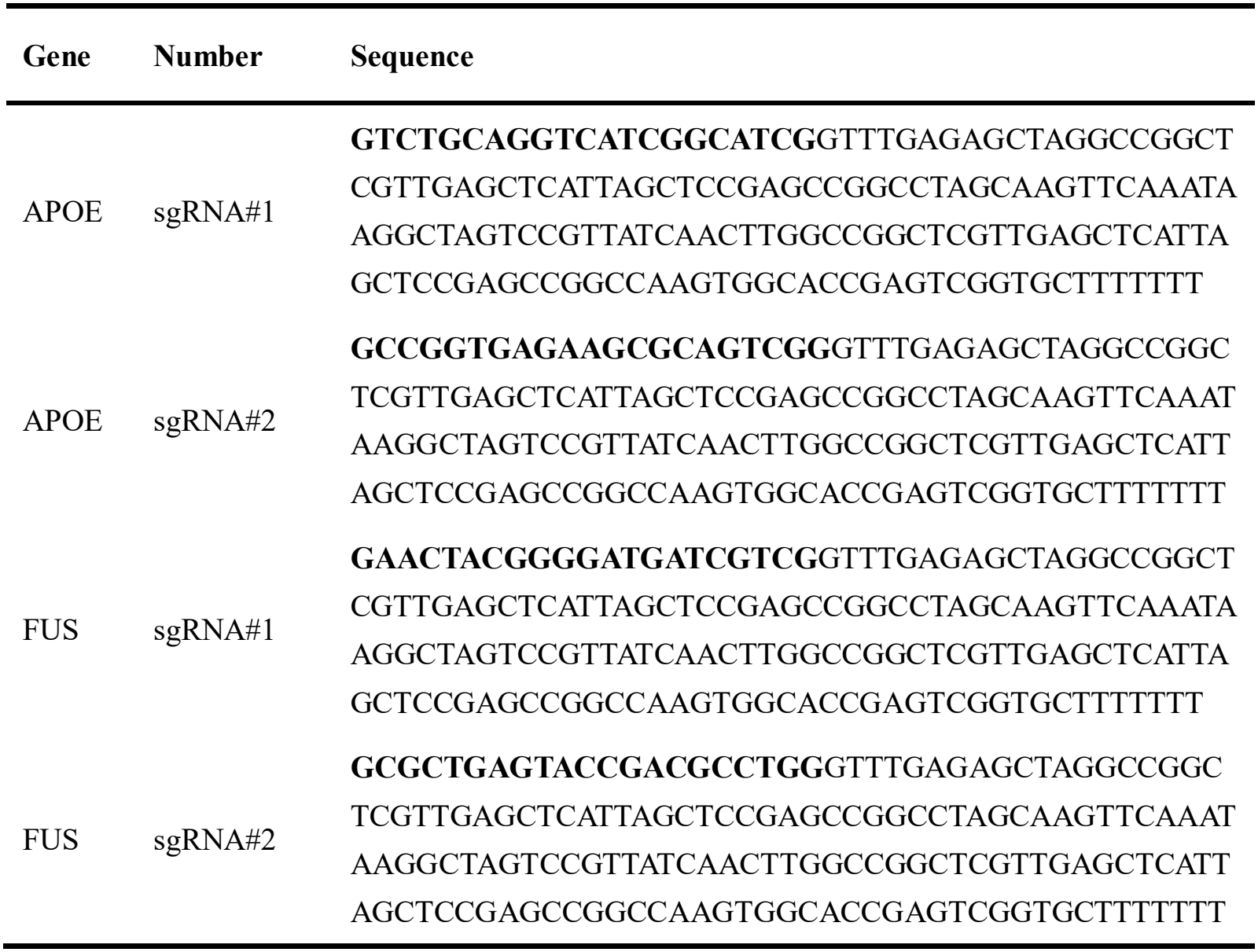
sgRNA sequence used for fCRISPR.

**Supplementary Table 3.**
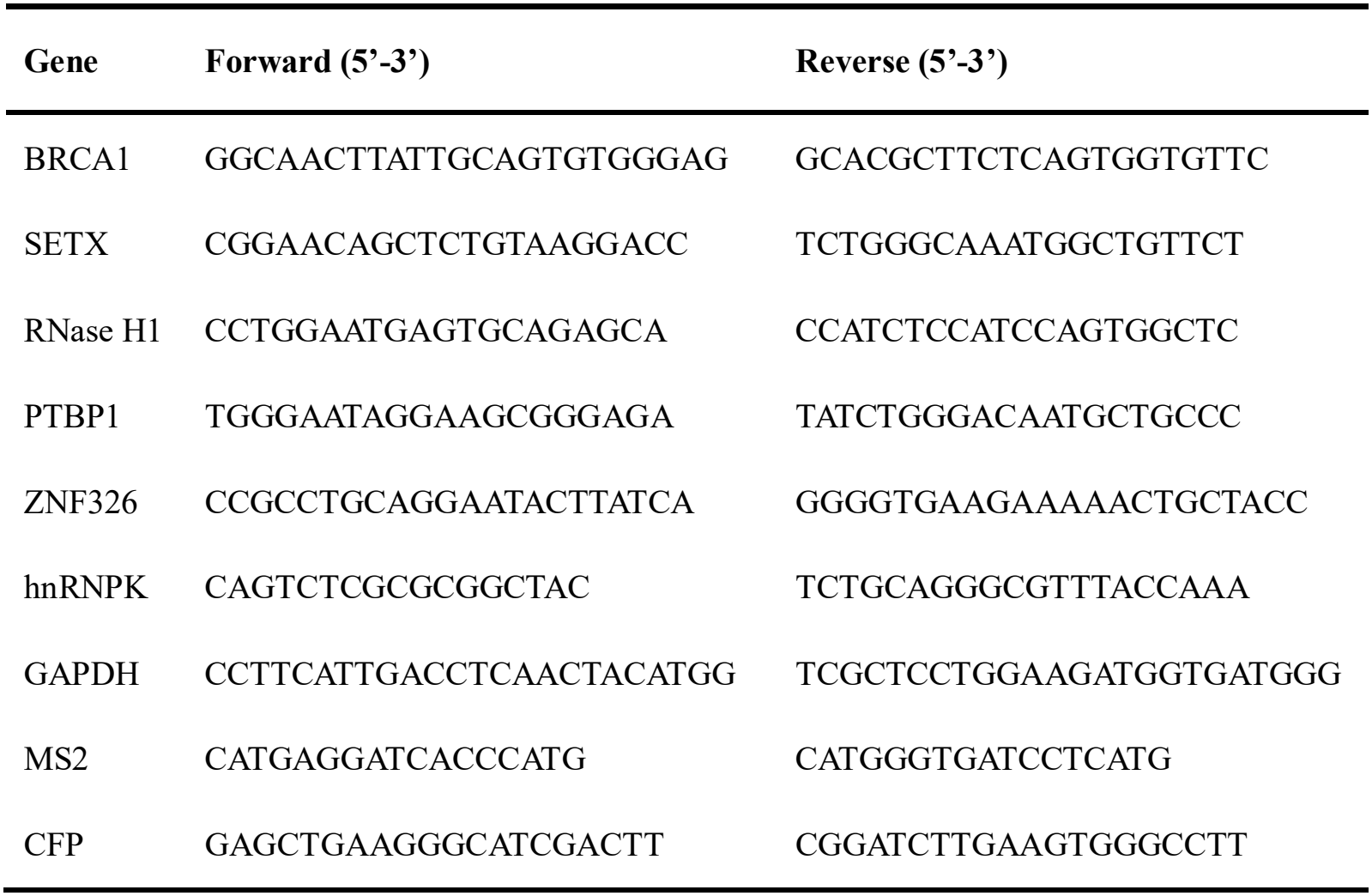
Primers used for RT-qPCR.

